# Divergent Oxgr1a succinate receptors mark ionocyte and myogenic compartments in zebrafish

**DOI:** 10.64898/2026.12.11.772893

**Authors:** Salim Hanna, Daniele Doronzo, Ricardo Tenente, Aslihan Shenol, Rodrigo A. Morales Castro, Eduardo J. Villablanca, Maria Sofia Espejo, Mélanie Planque, Jan Remsik, Ermelinda Porpiglia, Oksana Dmytriyeva, Jonas T. Treebak, Pia Rengtved Lundegaard, Thue W. Schwartz

## Abstract

Succinate functions as both a tricarboxylic acid cycle intermediate and an extracellular metabolic stress signal, yet its sensing mechanisms outside mammals remain poorly defined. Here we define a succinate-sensing system of G protein–coupled receptors (GPCRs) in zebrafish. Using motif-guided candidate discovery and functional deorphanization, we identify two zebrafish succinate receptors, Oxgr1a.1 and Oxgr1a.2, with distinct ligand selectivity and G protein coupling. Molecular dynamics simulations and targeted mutagenesis identify a conserved arginine network underlying dicarboxylate recognition and residues that tune ligand discrimination and potency. Gene expression mapping localizes these receptors to distinct anatomical contexts, with *oxgr1a.2* detected in muscle-associated cell populations including myogenic lineage cells and *oxgr1a.1* enriched in ion-transport epithelia of gills and skin. Spatial metabolomics identifies a hypoxia-induced, spatially restricted succinate enrichment in adult gills within *oxgr1a.1*-enriched regions. Together, these findings extend succinate receptor biology beyond mammals and define its organization in a non-mammalian vertebrate.

**One-sentence summary:** Zebrafish use two divergent succinate receptors that mark gill ionocytes and muscle myogenic cells, with hypoxia creating local succinate niches.

## Introduction

Cellular metabolism generates small molecules (metabolites) whose concentrations change rapidly with nutrient availability and cellular demands. Beyond serving as substrates and intermediates, several metabolites act as signals that communicate local metabolic state to neighboring cells through dedicated receptors, particularly G protein–coupled receptors (GPCRs) (*1*). A distinctive feature of metabolite GPCR signaling is its spatial organization. Metabolites are often produced and sensed locally in an autocrine or paracrine fashion, and receptors are tuned to respond to compartmental concentrations that can differ substantially from those in the circulation (*2*).

Succinate has emerged as a prototypical metabolic messenger. Although best known as a tricarboxylic acid cycle intermediate, its abundance rises rapidly when respiratory demand exceeds capacity or oxygen becomes limiting, linking succinate accumulation to mitochondrial stress (*3–5*). In parallel to its intracellular functions, succinate can also be released extracellularly under acidic conditions, enabling it to signal local metabolic stress to neighboring cells (*6, 7*).

The best-characterized extracellular sensor for succinate is succinate receptor 1 (SUCNR1, formerly GPR91) (*8, 9*). Since its deorphanization, SUCNR1 has been implicated across diverse tissues and biological programs (*4, 10*). Mechanistically, dicarboxylate recognition by SUCNR1 depends on a conserved network of positively charged arginine residues that coordinate succinate’s two carboxyl groups (*11, 12*). Related dicarboxylate-sensing motifs are conserved across the SUCNR1/OXGR1 (formerly GPR99) receptor family, and recent structural and simulation studies suggest that ligand recognition in these receptors is best understood as a dynamic binding pathway rather than a single static pose, with sequential engagement of an extracellular vestibule and a deeper orthosteric site (*11, 13*). These advances motivate pathway- and motif-guided strategies for identifying succinate-sensing GPCRs across species.

Despite extensive characterization of succinate signaling in mammals, it remains unclear how this signaling logic extends to other vertebrates. Addressing this question is both conceptually and practically important. Non-mammalian vertebrate models can provide tissue-level context for metabolite receptor biology, but only if the relevant receptors are first defined. Zebrafish (*Danio rerio*) offer a useful model for this because receptor biology can be examined across whole-animal tissues under defined metabolic perturbations. However, a clear SUCNR1 ortholog has not been annotated in major zebrafish genome resources (NCBI RefSeq; Ensembl *Danio rerio*, release 115; ZFIN), making receptor identification a prerequisite for studying succinate signaling in zebrafish.

Here, we define a zebrafish succinate-sensing GPCR system and connect receptor biochemistry to tissue expression. Using a motif- and function-guided approach, we identify zebrafish succinate-responsive GPCRs and combine pharmacological profiling, molecular dynamics (MD) simulations, and targeted mutagenesis to resolve determinants of ligand recognition, selectivity, and signaling. Guided by receptor distribution across adult tissues, we then use spatial metabolomics to test whether hypoxia generates localized succinate-enriched metabolic microenvironments in vivo.

## Results

### Conserved succinate-binding architecture defines functional zebrafish Oxgr1a receptors

To identify potential zebrafish orthologs of the mammalian succinate receptor SUCNR1, we queried the zebrafish proteome using the human SUCNR1 protein sequence. The top-scoring candidates were annotated GPCRs (fig. S1A), and phylogenetic analysis grouped five zebrafish sequences—Oxgr1a.1, Oxgr1a.2, Oxgr1a.3, Oxgr1, and Oxgr1-like—with human OXGR1 and SUCNR1 (Fig. 1A). Although annotation based on global sequence similarity assigns these receptors to the OXGR1 lineage (fig. S1B), alignment of residues forming the canonical succinate-binding pathway (Fig. 1, B and C) revealed that Oxgr1a.1, Oxgr1a.2, and Oxgr1a.3 uniquely retain all five conserved arginine residues essential for ligand coordination in SUCNR1 (Fig. 1C). By contrast, Oxgr1 and Oxgr1-like lack key components of this motif, predicting a diminished capacity to bind dicarboxylates. Thus, we hypothesized that Oxgr1a.1, Oxgr1a.2, and Oxgr1a.3 are likely capable of binding succinate (or structurally related metabolites such as α-ketoglutarate), whereas Oxgr1 and Oxgr1-like are predicted to show reduced or absent capacity to sense succinate.

**Fig. 1.**
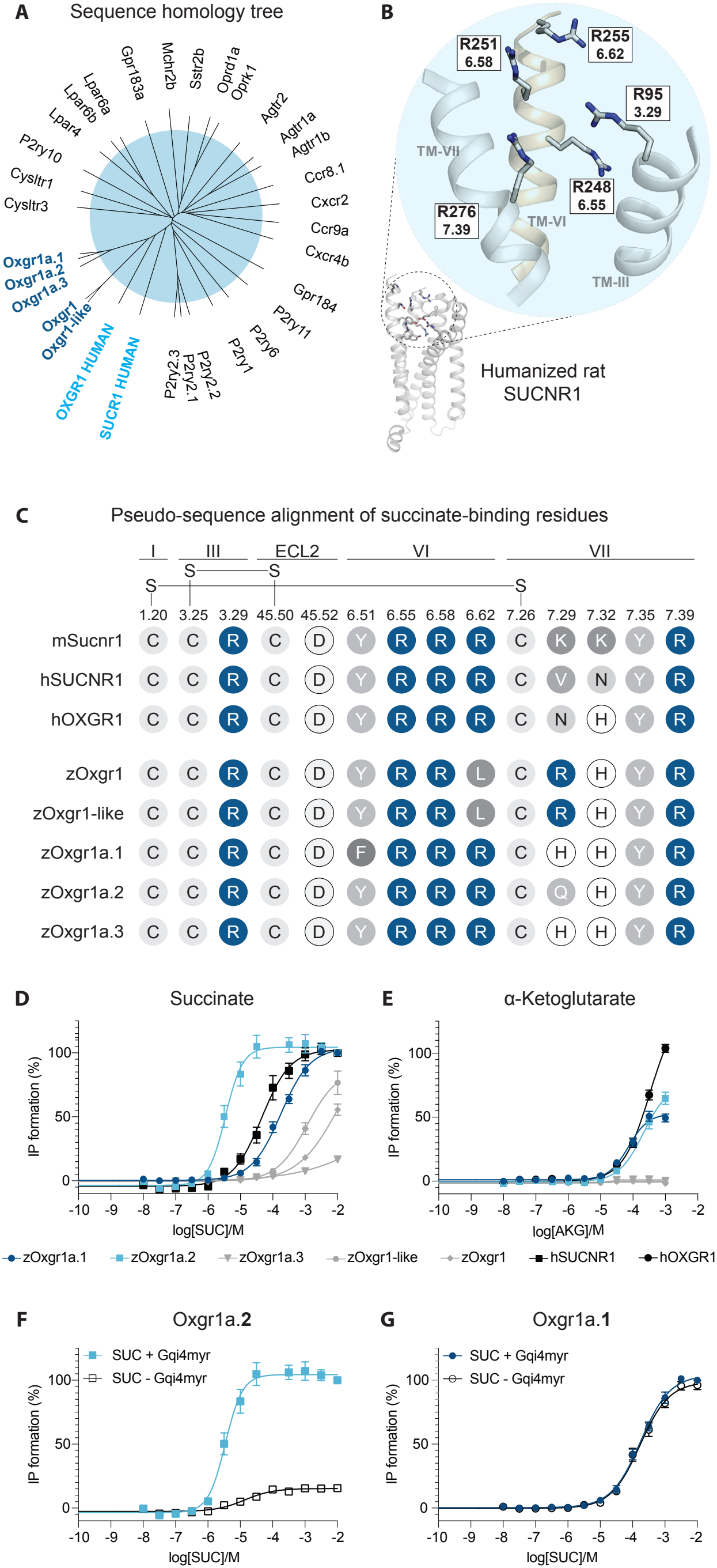
Zebrafish Oxgr1a paralogs retain conserved succinate-binding motifs, respond to dicarboxylate metabolites, and exhibit distinct G-protein coupling preferences. **(A)** Sequence homology tree generated from the top BLAST hits obtained when querying the zebrafish proteome with human SUCNR1, together with human OXGR1 and SUCNR1 (light blue). Five zebrafish proteins (dark blue)—Oxgr1a.1, Oxgr1a.2, Oxgr1a.3, Oxgr1, and Oxgr1-like—cluster with the human receptors. **(B)** Experimental structure of humanized rat SUCNR1 (PDB ID: 6RNK) highlighting the conserved arginine network (R95^3.29^, R248^6.55^, R251^6.58^, R255^6.62^, R276^7.39^) forming the mammalian succinate-binding pathway. **(C)** Alignment of residues corresponding to the succinate-binding pathway across mammalian and zebrafish sequences. Zebrafish Oxgr1a.1, Oxgr1a.2, and Oxgr1a.3 retain all five key arginine residues (blue), whereas Oxgr1 and Oxgr1-like lack one or more conserved positions. Positions are numbered according to the Ballesteros–Weinstein GPCR scheme. **(D and E)** Dose–response curves for succinate (D) and α-ketoglutarate (E) in transiently transfected COS-7 cells; IP accumulation is shown as percentage of maximal signal. Oxgr1a.1 and Oxgr1a.2 are activated by both metabolites, while Oxgr1a.3, Oxgr1, and Oxgr1-like show minimal or absent signaling. Succinate responses are normalized to maximal hSUCNR1 activation (100%), and α-ketoglutarate responses to maximal hOXGR1 activation (100%). **(F and G)** Succinate-induced IP accumulation in cells expressing Oxgr1a.2 (F) or Oxgr1a.1 (G) with or without the chimeric G-protein Gqi4myr. Oxgr1a.1 signals independently of Gqi4myr, whereas Oxgr1a.2 requires Gqi4myr, consistent with Gi coupling. Data are mean ± SEM from 3 independent experiments.

We next profiled these receptors pharmacologically in transiently transfected COS-7 cells using an inositol phosphate (IP) accumulation assay. Oxgr1a.1 and Oxgr1a.2 responded robustly to succinate and α-ketoglutarate, while Oxgr1a.3, Oxgr1, and Oxgr1-like showed minimal or no activity (Fig. 1, D and E). Oxgr1a.1 responded to both metabolites, showing an EC_50_ of ∼73 µM for α-ketoglutarate and ∼177 µM for succinate, indicating that this receptor is activated by either dicarboxylate within overlapping concentration ranges. In contrast, Oxgr1a.2 displayed high-affinity activation by succinate (EC_50_ ∼3.6 µM) and substantially lower sensitivity to α-ketoglutarate (EC_50_ ∼228 µM). These profiles indicate that Oxgr1a.1 is activated by both succinate and α-ketoglutarate across overlapping concentration ranges, whereas Oxgr1a.2 functions as a succinate-selective receptor.

To extend ligand profiling, we screened several structurally related dicarboxylates, including maleate, cis-epoxysuccinate (CES), and D- and L-2-hydroxyglutarate. Maleate and CES activated Oxgr1a.1 and Oxgr1a.2, whereas Oxgr1a.3 showed no response and neither hydroxyglutarate enantiomer elicited signaling in any receptor (fig. S2, A to C). Because human OXGR1 has previously been proposed to function as a leukotriene receptor (*14, 15*), we tested LTB_4_, LTC_4_, LTD_4_, and LTE_4_ on all zebrafish paralogs and hOXGR1; none produced detectable activation (fig. S2, D to I). Motivated by recent reports that OXGR1 can act as a receptor for itaconate (*16*), we evaluated itaconate as a potential ligand. Most receptors showed measurable signaling, although with different amplitudes, and notably, itaconate efficacy in Oxgr1a.1, Oxgr1a.2, and hSUCNR1 was ∼1.8-fold higher than that of hOXGR1, the annotated mammalian itaconate receptor (fig. S2J).

Despite retaining the conserved arginine network, Oxgr1a.3 showed no detectable activation by any tested ligand (Fig. 1, D and E, and fig. S2, C, F, and J), even though it was expressed in the cells (fig. S2K), suggesting that impaired ligand binding or intracellular signaling underlies its non-responsiveness.

**Fig. 2.**
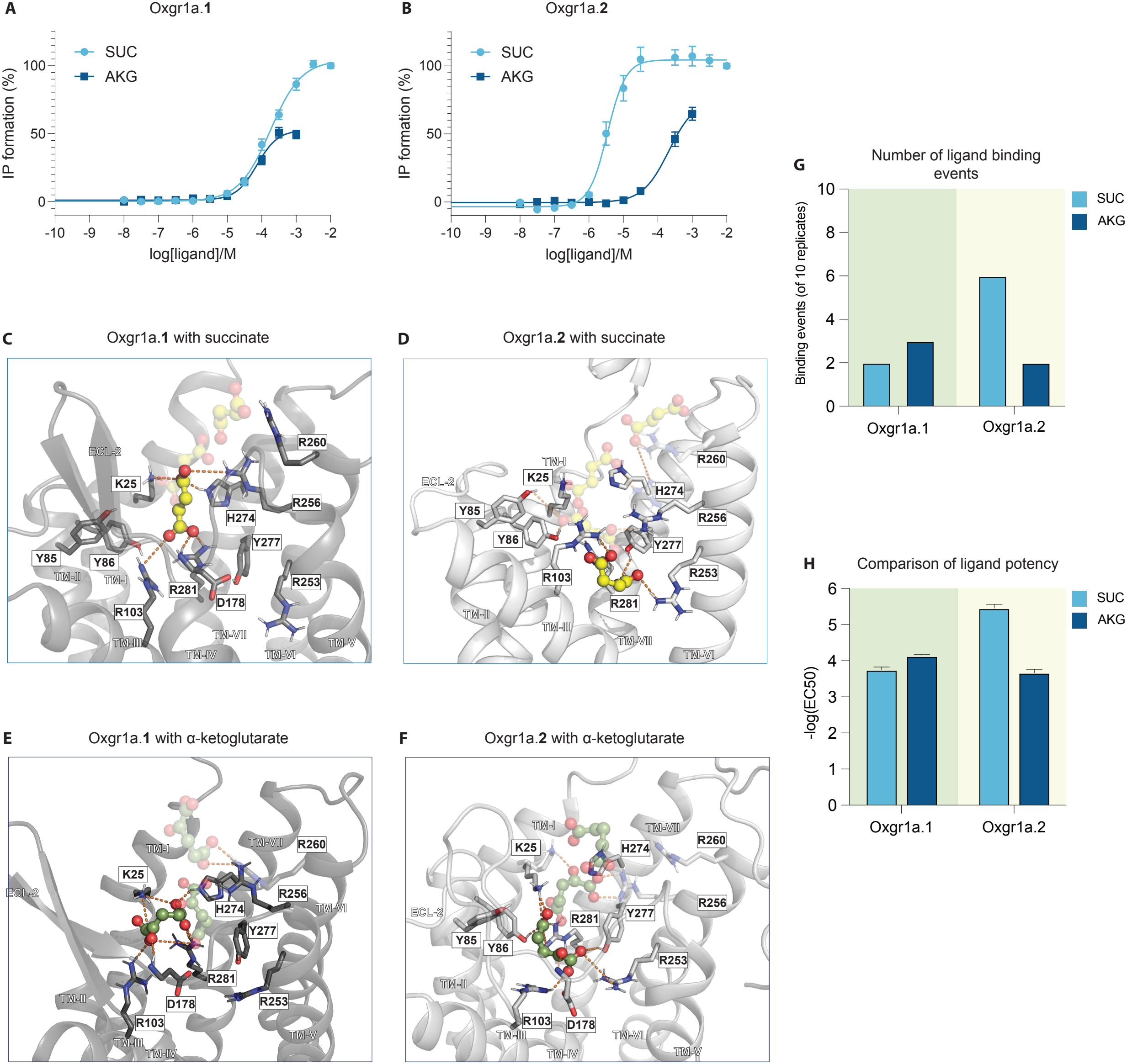
Differential ligand sensitivities and MD simulations of dicarboxylate recognition by zebrafish Oxgr1a paralogs. **(A and B)** Concentration–response curves for succinate (SUC) and α-ketoglutarate (AKG) in transiently transfected COS-7 cells expressing Oxgr1a.1 (A) or Oxgr1a.2 (B), highlighting receptor-specific potency differences. **(C to F)** Representative snapshots along binding trajectories from MD simulations of succinate with Oxgr1a.1 (C) and Oxgr1a.2 (D), and α-ketoglutarate with Oxgr1a.1 (E) and Oxgr1a.2 (F). Earlier time points are shown with increasing transparency to illustrate the progression of a representative binding event, in which the ligand passes through the extracellular vestibule and engages the conserved arginine network of the orthosteric pocket. **(G)** Number of ligand binding events, summed across the 10 replicates for each receptor–ligand system. **(H)** Comparison of ligand potencies (−log EC_50_) for SUC and AKG at Oxgr1a.1 and Oxgr1a.2. Data in (A) and (B) are mean ± SEM and representative of 3 independent experiments. (G) n = 10 independent MD replicates per receptor–ligand combination; (H) −log EC50 from the curves in (A) and (B).

### Oxgr1a.1 and Oxgr1a.2 have divergent G-protein coupling preferences

Given their robust ligand responsiveness, we next investigated the G-protein coupling preferences of Oxgr1a.1 and Oxgr1a.2 using the chimeric G-protein Gqi4myr, which enables receptors that normally couple to G_i_ to signal through the G_q_ pathway (*17*), making their signaling detectable using the IP accumulation assay. hSUCNR1, a predominantly G_i_-coupled receptor (*8*), displayed a ∼15-fold increase in succinate potency upon co-expression with Gqi4myr (EC₅₀ ∼670 µM to ∼45 µM; fig. S2L). Under the same conditions, Oxgr1a.2 produced no measurable succinate-induced signaling in the absence of Gqi4myr but exhibited a robust response when Gqi4myr was present (Fig. 1F), indicating dependence on G_i_-compatible transduction in this assay format. In contrast, hOXGR1 and Oxgr1a.1 showed indistinguishable succinate dose–response curves with or without Gqi4myr (fig. S2M and Fig. 1G), consistent with activation of the endogenous G_q_ pathway. Moreover, hSUCNR1 did not respond to α-ketoglutarate regardless of Gqi4myr (fig. S2N). hOXGR1 and Oxgr1a.1 showed no detectable change in the presence of Gqi4myr (fig. S2, O and P), whereas Oxgr1a.2 required Gqi4myr to signal (fig. S2Q). Together, these data reveal that Oxgr1a.1 preferentially engages G_q_-like signaling, whereas Oxgr1a.2 is most consistent with G_i_-preferring signaling, demonstrating functional divergence between these paralogs despite their high sequence homology.

### Dicarboxylates engage a conserved arginine network across zebrafish paralogs

The markedly different succinate potencies of Oxgr1a.1 (Fig. 2A) and Oxgr1a.2 (Fig. 2B), despite their high sequence similarity and preservation of the succinate-binding pathway, prompted us to examine ligand engagement at the atomic level. We therefore performed MD simulations of Oxgr1a.1 and Oxgr1a.2 with succinate (Fig. 2, C and D) or α-ketoglutarate (Fig. 2, E and F), and of Oxgr1a.3 with succinate (fig. S3A), in each case placing the ligand in the solvent to observe spontaneous binding events. In these simulations, succinate adopted broadly similar binding poses in Oxgr1a.1 and Oxgr1a.2 and repeatedly engaged the conserved arginine network, indicating a shared binding mechanism that did not reveal an obvious structural explanation for the potency difference. Notably, Oxgr1a.3—despite lacking detectable signaling in cell-based assays—maintained succinate-bound states through the same interaction network.

Across simulations, ligand recognition was initiated by an electrostatic funnel formed by the most extracellularly exposed arginines of a five-arginine network (R260^6.62^, R256^6.58^). Three arginines (R260^6.62^, R256^6.58^, R253^6.55^) lie on consecutive turns of TM-VI, while R253^6.55^, R281^7.39^ (TM-VII), and R103^3.29^ (TM-III) line the deeper orthosteric pocket. R256^6.58^, centrally positioned in the network, links the vestibular R260^6.62^ to these deeper arginines. In the trajectories where binding occurred, ligands followed a common two-stage route (Fig. 2, C to F): (i) initial capture by R260^6.62^ in the extracellular vestibule, followed by engagement of R256^6.58^ and K25^1.31^; and (ii) transfer into the deep orthosteric pocket formed by R281^7.39^ and R103^3.29^ (with Y277^7.35^), into which R253^6.55^ also projects, with additional stabilizing contacts from H274^7.32^ and D178^45.52^ during the transition. This progression—from capture by R260^6.62^ to the orthosteric pocket, accompanied by a rearrangement of the R256^6.58^ side chain—was most clearly resolved for Oxgr1a.2 with succinate, which sampled more and longer binding events than the other systems (Fig. 2G and fig. S3B). Across receptors and ligands, the relative number of binding events broadly paralleled the rank order of measured potencies (Fig. 2, G and H), although this correspondence should be interpreted cautiously given the small number of receptor–ligand combinations and the sensitivity of binding frequency to simulation parameters. Together, these simulations indicate that a conserved two-stage binding mechanism operates across Oxgr1a paralogs and identify residues whose contributions to ligand capture and stabilization can be tested by mutagenesis.

### Targeted mutagenesis validates key residues governing ligand stabilization and specificity

Guided by the MD-derived interaction network, we performed targeted mutagenesis of residues predicted to contribute to ligand capture and stabilization. Mutation of the deep-pocket anchor R281^7.39^ abolished signaling to both succinate and α-ketoglutarate in Oxgr1a.1, and in Oxgr1a.2 left only a residual succinate response reaching ∼40% of the wild-type maximum at the highest concentrations tested, identifying this residue as essential for receptor activation by either ligand (Fig. 3, D and J). Disrupting the central TM-VI node R256^6.58^ shifted succinate potency ∼22-fold in Oxgr1a.1 (EC₅₀ ∼177 µM to ∼4 mM) and ∼14-fold in Oxgr1a.2 (EC₅₀ ∼3.6 µM to ∼50 µM), abolished α-ketoglutarate signaling in Oxgr1a.1 and reduced it to ∼10% of the wild-type maximum in Oxgr1a.2 (Fig. 3, B and H), consistent with a key role in ligand transfer into the orthosteric site. By contrast, H274^7.32^ showed ligand selectivity: H274A shifted succinate potency ∼6-fold in Oxgr1a.1 (EC₅₀ ∼177 µM to ∼1 mM) and ∼11-fold in Oxgr1a.2 (EC₅₀ ∼3.6 µM to ∼40 µM), while α-ketoglutarate signaling was undetectable up to 1 mM in Oxgr1a.1 and reduced to below 10% of the wild-type maximum in Oxgr1a.2 (Fig. 3, C and I), supporting a preferential role in α-ketoglutarate stabilization. Reciprocal substitutions at position 6.51 (Fig. 3F) produced opposing effects on succinate potency: F249Y in Oxgr1a.1 increased succinate potency (∼6-fold; EC_50_ ∼177 µM to ∼29 µM), whereas Y249F in Oxgr1a.2 decreased succinate potency (∼4-fold; EC_50_ ∼3.6 µM to ∼13 µM) (Fig. 3, E and K). Mutations at the adjacent position 271 (H271A in Oxgr1a.1; Q271A in Oxgr1a.2) shifted succinate potency less than 2-fold in both receptors but reduced the maximal α-ketoglutarate response to ∼35% and ∼40% of wild type, respectively (Fig. 3, A and G), indicating a contribution to α-ketoglutarate signaling rather than to succinate potency.

**Fig. 3.**
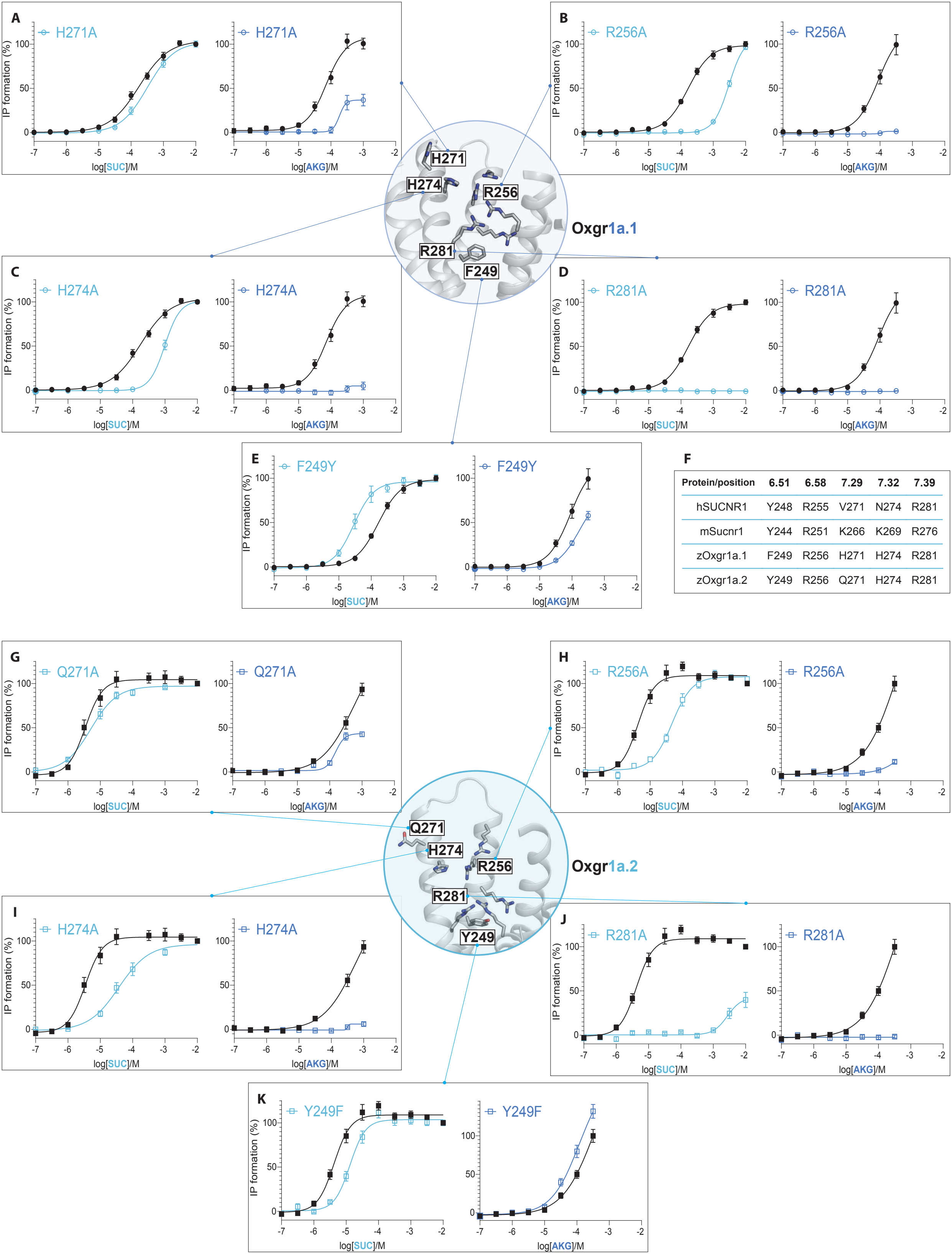
MD-guided mutagenesis identifies conserved determinants of succinate and α-ketoglutarate signaling. **(A to E)** Dose–response curves (IP accumulation) for succinate (SUC) and α-ketoglutarate (AKG) in transiently transfected COS-7 cells expressing wild-type Oxgr1a.1 (black) or the indicated point mutants (blue): H271A (A), R256A (B), H274A (C), R281A (D), and F249Y (position 6.51; E). **(F)** Sequence comparison of selected binding-site positions (6.51, 6.58, 7.29, 7.32, 7.39) across human and mouse SUCNR1 and zebrafish Oxgr1a.1 and Oxgr1a.2. **(G to K)** As in (A) to (E) for wild-type Oxgr1a.2 and the indicated point mutants: Q271A (G), R256A (H), H274A (I), R281A (J), and Y249F (position 6.51; K). Structural insets indicate the positions of mutated residues within the predicted binding pocket. Data are mean ± SEM from 3 independent experiments.

The mutagenesis experiments map a conserved, arginine-centered binding mechanism for dicarboxylates and identify determinants of ligand selectivity, including an α-ketoglutarate-sensitive H274^7.32^ node and a potency-modulating residue at position 6.51.

### *oxgr1a.1* and *oxgr1a.2* have distinct expression patterns in zebrafish

Given the divergence in ligand preference and coupling, we next asked whether Oxgr1a.1 and Oxgr1a.2 are expressed in distinct physiological contexts *in vivo*. RT-qPCR across early development (48–120 hours post-fertilization, hpf) detected *oxgr1a.1* and *oxgr1a.2* transcripts, whereas *oxgr1a.3*, *oxgr1*, and *oxgr1-like* remained beyond detection (Fig. 4A and fig. S4A). Consistent with this, *in situ* hybridization showed clear signal for *oxgr1a.1* and *oxgr1a.2* at 48 hpf (Fig. 4B and fig. S4B) and 120 hpf (Fig. 4C and fig. S4C), while *oxgr1a.3* showed no signal at either stage (fig. S4, D and E); *myod1* and *dapB* served as positive and negative controls, respectively (fig. S4, F and G). In adult zebrafish, *oxgr1a.1* signal was enriched in epithelial tissues, most prominently gills and skin, and was also detectable in kidney structures, with minimal signal in skeletal muscle (Fig. 4D). In contrast, *oxgr1a.2* was detected in gills and kidney but hardly in skin, while appearing in scattered cells within skeletal muscle (Fig. 4E). Moreover, detectable signal for both receptors was observed in the liver and testis (fig. S5, A and B). Together, these data provide an anatomical framework for the functional divergence of Oxgr1a.1 and Oxgr1a.2, separating an epithelial-enriched *oxgr1a.1* program from an *oxgr1a.2* program that extends into muscle-associated cell populations.

**Fig. 4.**
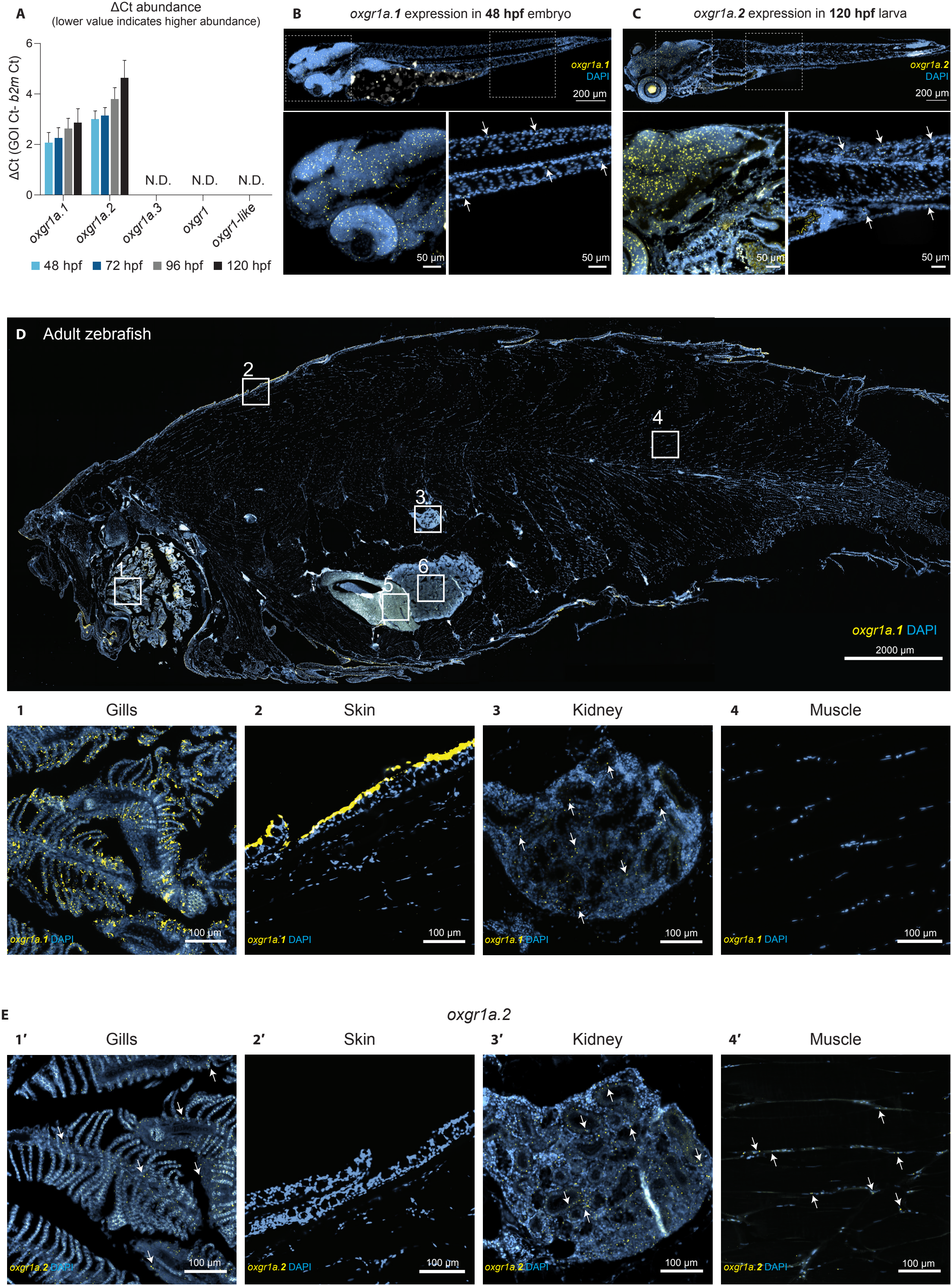
*oxgr1a.1* and *oxgr1a.2* show distinct developmental and adult tissue expression patterns. **(A)** Developmental RT-qPCR profiling of *oxgr1* paralogs from 48–120 hpf. Transcript abundance is shown as ΔCt (GOI Ct – *b2m* Ct; lower values indicate higher abundance). *oxgr1a.1* and *oxgr1a.2* are detected across stages, whereas *oxgr1a.3*, *oxgr1*, and *oxgr1-like* are not detected (N.D.). **(B and C)** Fluorescent *in situ* hybridization showing *oxgr1a.1* expression in a 48 hpf embryo (B) and *oxgr1a.2* expression in a 120 hpf larva (C). Boxed regions indicate higher-magnification views; arrows mark representative signal. **(D)** Adult zebrafish sagittal section showing oxgr1a.1 signal. Numbered boxes indicate regions shown at higher magnification below: 1 gills, 2 skin, 3 kidney, 4 skeletal muscle; boxes 5 and 6 (liver and testis) are shown in fig. S5. **(E)** Matched high-magnification views of oxgr1a.2 signal in the same regions (1′ gills, 2′ skin, 3′ kidney, 4′ skeletal muscle); the corresponding sagittal overview is shown in fig. S5A. Arrows mark representative positive cells/structures. DNA is counterstained with DAPI. Scale bars as indicated.

In the central nervous system (CNS), *oxgr1a.1* and *oxgr1a.2* signals were not detected in the adult spinal cord, including in *npas4a*-positive neurons, indicating that the receptors are not expressed in the adult CNS under normal conditions (fig. S6, A and B). In adult gonads, *oxgr1a.1* signal was detected in testis but not ovary, whereas *oxgr1a.2* was detected in both testis and ovary; in both tissues, receptor signal did not overlap with *vasa*-positive germ cells, consistent with expression in non-germ (supporting/stromal) cell populations (fig. S6, C and D).

### *oxgr1a.2* expression in adult muscle associates with myogenic activation markers

Given the discrete *oxgr1a.2* signal in adult skeletal muscle, we next sought to define the muscle cell population expressing *oxgr1a.2* using multiplex RNAscope. We hypothesized that *oxgr1a.2* would localize to macrophages, as reported for its human ortholog (*18*); however, we co-detected it with the macrophage marker *mpeg1.1* only at 120 hpf in the caudal hematopoietic tissue (fig. S7A). Overlap was not evident at 48 hpf and was minimal in adult muscle (fig. S7, B to E). We next examined stromal/interstitial cells using the ECM-associated marker *col5a1* and found partial overlap with *oxgr1a.2* (Fig. 5A), consistent with stromal enrichment reported for *SUCNR1* in mammalian muscle (*7*). Quantification showed that many *oxgr1a.2+* cells fell outside the *col5a1*+ stromal population. We therefore co-probed for *oxgr1a.2* with the myogenic regulatory factors *myod* and *myog*. *oxgr1a.2* was detected in a subset of *myod+* and/or *myog+* cells (Fig. 5B), indicating that *oxgr1a.2* expression extends into the myogenic lineage.

**Fig. 5.**
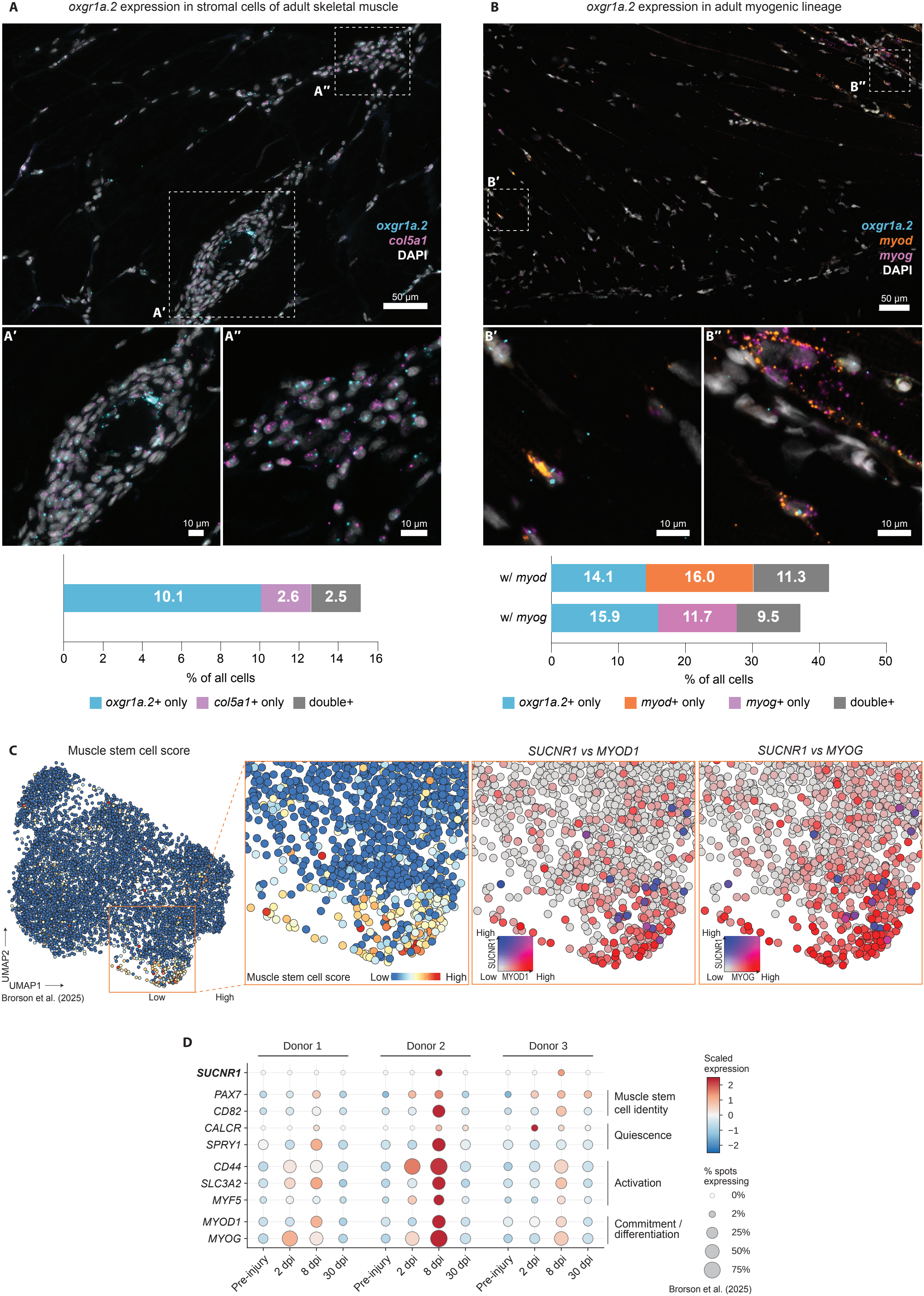
*oxgr1a.2* expression in adult skeletal muscle intersects stromal and myogenic activation compartments and aligns with myogenic programs in human injury data. **(A)** Multiplex RNAscope in adult zebrafish skeletal muscle showing *oxgr1a.2* co-detection with the stromal/interstitial marker *col5a1*. Boxed regions are shown at higher magnification (A′, A″). Bar plot quantifies the fractions of cells positive for *oxgr1a.2* only, *col5a1* only, or double-positive. n = 1 fish, 6 images. **(B)** Multiplex RNAscope showing *oxgr1a.2* co-detection with the myogenic regulatory factors *myod* and *myog*. Boxed regions are shown at higher magnification (B′, B″). Bar plots summarize the distribution of *oxgr1a.2* positivity relative to *myod* and *myog* as indicated. n = 3 fish, 42 images. **(C)** Re-analysis of a published human skeletal muscle injury spatial transcriptomics dataset showing low-dimensional embedding colored by muscle stem cell program score and by *SUCNR1* signal relative to *MYOD1* or *MYOG* (*19*). **(D)** Expression of *SUCNR1* and muscle stem cell state markers in each donor before injury and at 2, 8, and 30 days post-injury (dpi). Dot size indicates the proportion of spots with detectable expression of each gene; color indicates average expression scaled across samples. DNA is counterstained with DAPI. Scale bars as indicated.

To assess whether this association between succinate receptor expression and myogenic programs is conserved in humans, we next examined a publicly available human spatial transcriptomics dataset of skeletal muscle injury (*19*). In this dataset, *SUCNR1* was enriched in regions with higher muscle stem cell score, together with *MYOD1* and *MYOG* (Fig. 5C). Resolved by donor, *SUCNR1* was sparsely detected and confined to 8 dpi in two of three donors, coinciding with peak expression of muscle stem cell activation and myogenic commitment markers (Fig. 5D). Together, these analyses suggest a cross-species association between succinate receptor expression and myogenic programs.

### Cell-type mapping identifies ionocyte-enriched *oxgr1a.1* expression in adult gills

To define the *oxgr1a.1*+ cells in adult tissues, we first interrogated a publicly available zebrafish gill scRNA-seq dataset (*20*). *oxgr1a.1* transcripts were enriched in epithelial populations, including cell types associated with ion and solute transport (fig. S8A). Because ionocytes are shared between gills and skin and exhibit high metabolic demand, we prioritized the ionocyte lineage for *in situ* validation. Using multiplex RNAscope, we co-detected *oxgr1a.1* with the pan-ionocyte lineage marker *foxi3b* and observed enrichment of *oxgr1a.1* in *foxi3b*+ cells in adult gills (Fig. 6A). We then tested whether *oxgr1a.1* maps to specific ionocyte subtypes using established subtype markers (*slc12a10.2*, NCC; *atp6v1aa*, HR; *trpv6*, NaR). *oxgr1a.1* co-localized with all three subtype markers, most frequently with *slc12a10.2* and least frequently with *trpv6*, indicating that *oxgr1a.1* is not restricted to a single ionocyte subtype (Fig. 6B). Notably, while *foxi3b*+ ionocytes were readily detected in adult skin, *oxgr1a.1* showed little overlap with *foxi3b* in this tissue (fig. S8B). By contrast, in the adult intestine—another ionocyte-rich epithelium—*oxgr1a.1* signal was detected along the intestinal lining and more frequently coincided with *foxi3b*+ cells within mucosal folds (fig. S8C), suggesting tissue-dependent differences in the *oxgr1a.1*–ionocyte relationship.

**Fig. 6.**
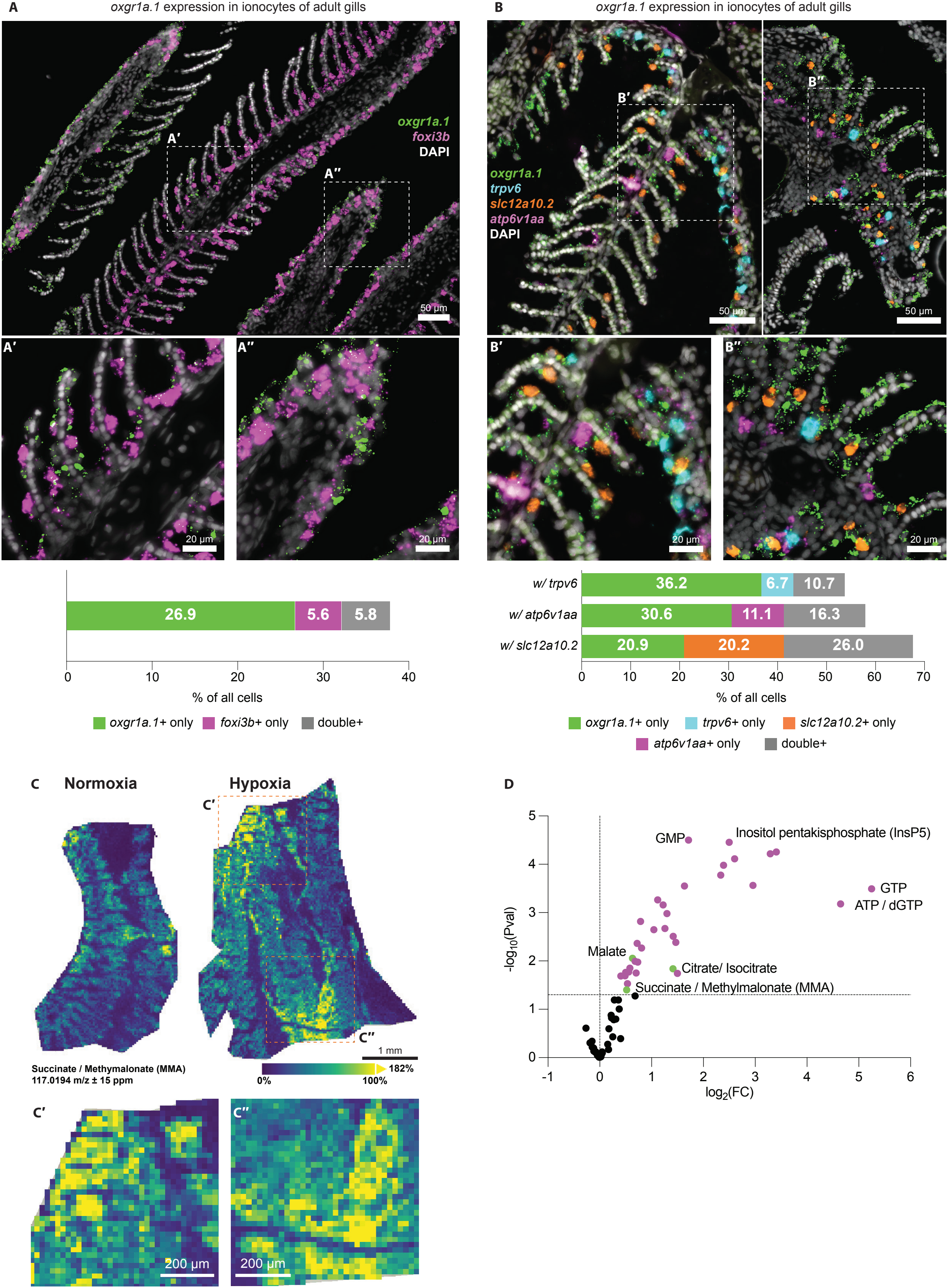
*oxgr1a.1* is enriched in gill ionocyte compartments and hypoxia induces spatially restricted succinate enrichment in adult gills. **(A)** Multiplex RNAscope in adult gills showing co-detection of *oxgr1a.1* with the pan-ionocyte lineage marker *foxi3b*. Boxed regions are shown at higher magnification (A′, A″). Bar plot summarizes the fractions of cells positive for *oxgr1a.1* only, *foxi3b* only, or double-positive. n = 1 fish, 6 images. **(B)** Multiplex RNAscope mapping *oxgr1a.1* across ionocyte subtypes using established markers (*trpv6*, NaR; *slc12a10.2*, NCC; *atp6v1aa*, HR). Boxed regions are shown at higher magnification (B′, B″). Bar plots summarize the fractions of cells positive for *oxgr1a.1* and each subtype marker as indicated. n = 3 fish, 23 images. **(C)** Spatial metabolomics ion intensity maps of the feature annotated as succinate/methylmalonate (MMA) (m/z 117.0194 ± 15 ppm) in adult gill sections under normoxia and after hypoxia exposure. Insets (C′, C″) show higher-magnification views of the indicated regions. Color bar indicates relative intensity normalized to the normoxia maximum (100%); the value at the right indicates the hypoxia maximum expressed as a percentage of the normoxia maximum (182%). **(D)** Differential abundance analysis of spatial metabolomics features comparing hypoxia versus normoxia, shown as log2(fold change) versus −log_10_(P value), with selected metabolites annotated. DNA is counterstained with DAPI. Scale bars as indicated.

To test whether *oxgr1a.1* marks broader epithelial compartments, we examined *epcam* and *slc18a2* (*vmat2*) and observed little overlap in adult gills or skin (fig. S9). Because ionocytes did not account for all *oxgr1a.1*+ cells, we returned to the gill scRNA-seq dataset and evaluated pavement-cell markers. *cldna* showed comparatively high cluster selectivity, but RNAscope revealed little overlap with *oxgr1a.1* in adult skin or gills (fig. S10). In adult skin, *oxgr1a.1* instead formed a superficial band above the pavement-cell layer. Co-detection with *sp7 (osterix)* suggested that osteoblast-lineage cells (*21*) may contribute to this signal in some fields, but this association was not consistent across sections (fig. S11). Collectively, these observations suggest that a subset of osteoblasts expresses *oxgr1a.1* in scales (dermal bone).

### Spatial metabolomics identifies a hypoxia-responsive succinate-enriched niche in adult gills

Given the expression of *oxgr1a.1* in gill ion-transport epithelia, we next asked whether hypoxia generates localized succinate-associated metabolic remodeling in these regions. Spatial ion mapping revealed that the feature annotated as succinate/methylmalonate (MMA; 117.0194 m/z) was elevated in gills under hypoxia relative to normoxia and, importantly, was not uniformly distributed across the tissue but concentrated in discrete subregions of the gill (Fig. 6C), pointing to anatomically restricted metabolic remodeling under low oxygen. Although the succinate/MMA feature showed more modest statistical support than the top-ranked metabolites in the differential analysis, hypoxic gills displayed a coordinated shift in central carbon and stress-associated metabolites, including malate, citrate/isocitrate, and multiple nucleotide species, alongside depletion of several fatty acids (Fig. 6D and fig. S12A). Notably, succinate/MMA, malate, and citrate/isocitrate exhibited closely related spatial patterns, consistent with a shared hypoxia-associated metabolic program rather than isolated metabolite changes (fig. S12, B and C). To place these spatial signatures in a cellular context, we interrogated the adult gill scRNA-seq dataset (*20*) for expression of the core succinate dehydrogenase subunits (*sdha*, *sdhb*, and *sdhc*), which couple succinate oxidation to the respiratory chain (*4*). All subunits were expressed in ionocyte populations, particularly HR and NaR cells (fig. S12D). These analyses identify a spatially restricted hypoxia-responsive metabolic niche in adult gills, marked by local succinate enrichment within the *oxgr1a.1*-enriched epithelia, consistent with localized metabolite signaling during metabolic stress.

## Discussion

A central finding of this study is that succinate sensing in zebrafish is organized as a diversified GPCR system rather than through a single SUCNR1-like receptor. Although Oxgr1a.1 and Oxgr1a.2 retain a conserved arginine-mediated dicarboxylate recognition network, they diverge in ligand selectivity, coupling preference, and tissue expression. This indicates that vertebrate metabolite receptor systems can preserve core recognition chemistry while redistributing signaling logic across distinct physiological contexts. These findings position zebrafish as a useful vertebrate model for linking metabolite receptor biochemistry to in vivo tissue context.

At the receptor level, our data support a conserved dicarboxylate-sensing architecture across vertebrates. Sequence analysis, MD simulations, and mutagenesis indicate that zebrafish Oxgr1a receptors use the same arginine network described for mammalian SUCNR1 (*11*), while additional residues tune ligand selectivity and potency. Notably, the pronounced difference in apparent succinate potency between Oxgr1a.1 and Oxgr1a.2 was not accompanied by clearly distinct succinate binding poses, indicating that determinants beyond the orthosteric binding mode, including activation-linked conformational changes, receptor–transducer coupling, and differences in the energy landscape connecting ligand-bound and active-state conformations, contribute to functional output. Cryo-EM structures of OXGR1 reported during preparation of this manuscript are consistent with the arginine coordination geometry captured in our simulations (*22, 23*), while refining the orthosteric binding mode: the equivalent 6.55 arginine is oriented away from the ligand, in line with the transient contacts made by R253^6.55^ in our trajectories.

Beyond succinate and α-ketoglutarate, both Oxgr1a.1 and Oxgr1a.2 responded to structurally related dicarboxylates, whereas leukotrienes and hydroxyglutarates did not elicit detectable activation in our assay format, refining the ligand space to dicarboxylates and close analogs. We also observed receptor responses to itaconate, although this finding should be interpreted cautiously given the influence of assay format and pathway readout on apparent efficacy. Consistent with recent cell-based reports (*16*), we did not detect LTE_4_ activation of hOXGR1 in this assay despite recent structural evidence for ligand engagement (*22*), suggesting that LTE_4_ responsiveness may be context-dependent or mechanistically distinct from orthosteric dicarboxylate signaling.

The two receptors also differed in signaling behavior. Oxgr1a.1 signaled through endogenous G_q_, whereas Oxgr1a.2 required Gqi4myr for detection in the IP assay, indicating that apparent EC_50_ values in this system reflect both ligand engagement and coupling efficiency. A similar separation between binding and signaling was evident for Oxgr1a.3, which retained succinate-bound states of comparable duration in simulations (fig. S3B) despite lacking measurable signaling in heterologous assays. These observations suggest that binding-competent and activation-competent receptor conformations can become decoupled during receptor evolution, such that a conserved orthosteric pocket does not guarantee productive signaling. Anatomically, the two functional receptors occupy distinct physiological contexts. *oxgr1a.2* is detected in adult skeletal muscle in association with myogenic marker-positive cells and partially overlapping stromal compartments, and human injury spatial transcriptomics similarly detects *SUCNR1*, albeit sparsely, within myogenic program neighborhoods in the context of regeneration. Together with a recent mouse study (*24*), these observations are consistent with an evolutionarily conserved association between succinate receptors and myogenic progenitor states, although the functional contribution of this axis to myogenic progenitor function and during muscle regeneration remains unresolved.

In parallel, *oxgr1a.1* is enriched in ion-transport epithelia, most prominently in the gills, where spatial metabolomics identified a hypoxia-induced, spatially restricted succinate enrichment together with coordinated changes in central carbon metabolites. These observations support the existence of a structured metabolic niche in *oxgr1a.1*-enriched epithelia and are consistent with localized metabolite signaling during stress. More broadly, this epithelial expression mirrors a recurring theme in mammals (*16, 25*), positioning succinate-family receptors at metabolically dynamic barrier surfaces.

Key limitations should be noted. Most functional profiling was performed in heterologous cells using an IP-based readout, which may not capture native coupling diversity. The spatial metabolomics signal remains annotated as succinate/methylmalonate. In addition, the tissue and cell-state maps are primarily associative. Despite these limitations, our data identify two functional zebrafish dicarboxylate-responsive GPCRs and show that conserved ligand-recognition logic can coexist with divergence in coupling and tissue expression. By linking receptor pharmacology and binding mechanism to anatomical context, this study establishes zebrafish as a vertebrate model for investigating how metabolite GPCR signaling is adapted to distinct tissue environments.

---

**Fig. S1.**
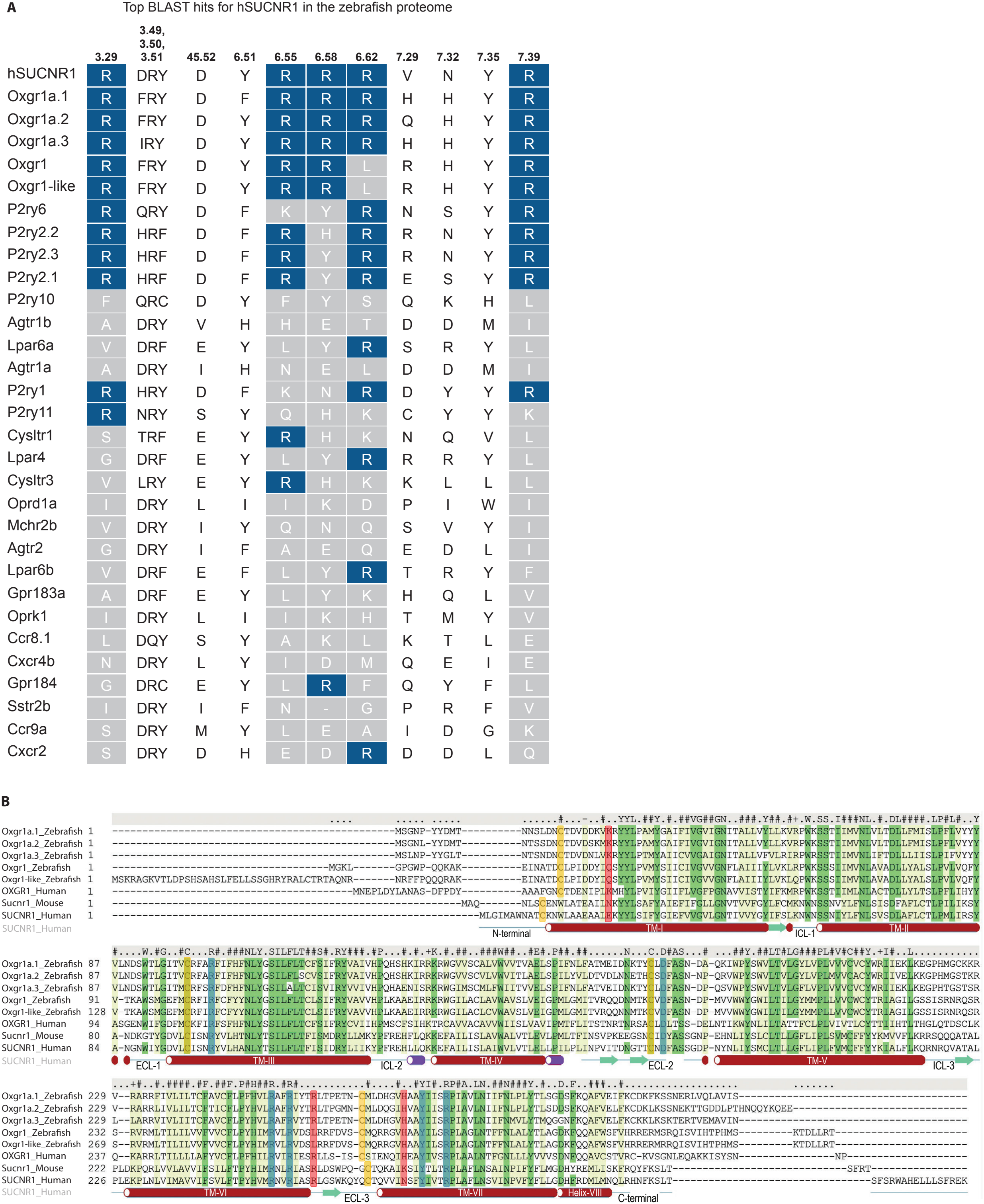
Top BLAST hits for SUCNR1 in the zebrafish proteome and sequence conservation across candidate receptors. **(A)** Summary of the top BLAST hits obtained by querying the zebrafish proteome with human SUCNR1, showing conservation at selected GPCR positions including the canonical DRY motif and residues corresponding to the succinate-binding pathway (positions numbered using the Ballesteros–Weinstein scheme). Blue shading indicates residue identity/retention at the indicated position across sequences. **(B)** Multiple sequence alignment of zebrafish candidate receptors (Oxgr1a.1, Oxgr1a.2, Oxgr1a.3, Oxgr1, Oxgr1-like) with mammalian SUCNR1 orthologs (human and mouse) and human OXGR1.

**Fig. S2.**
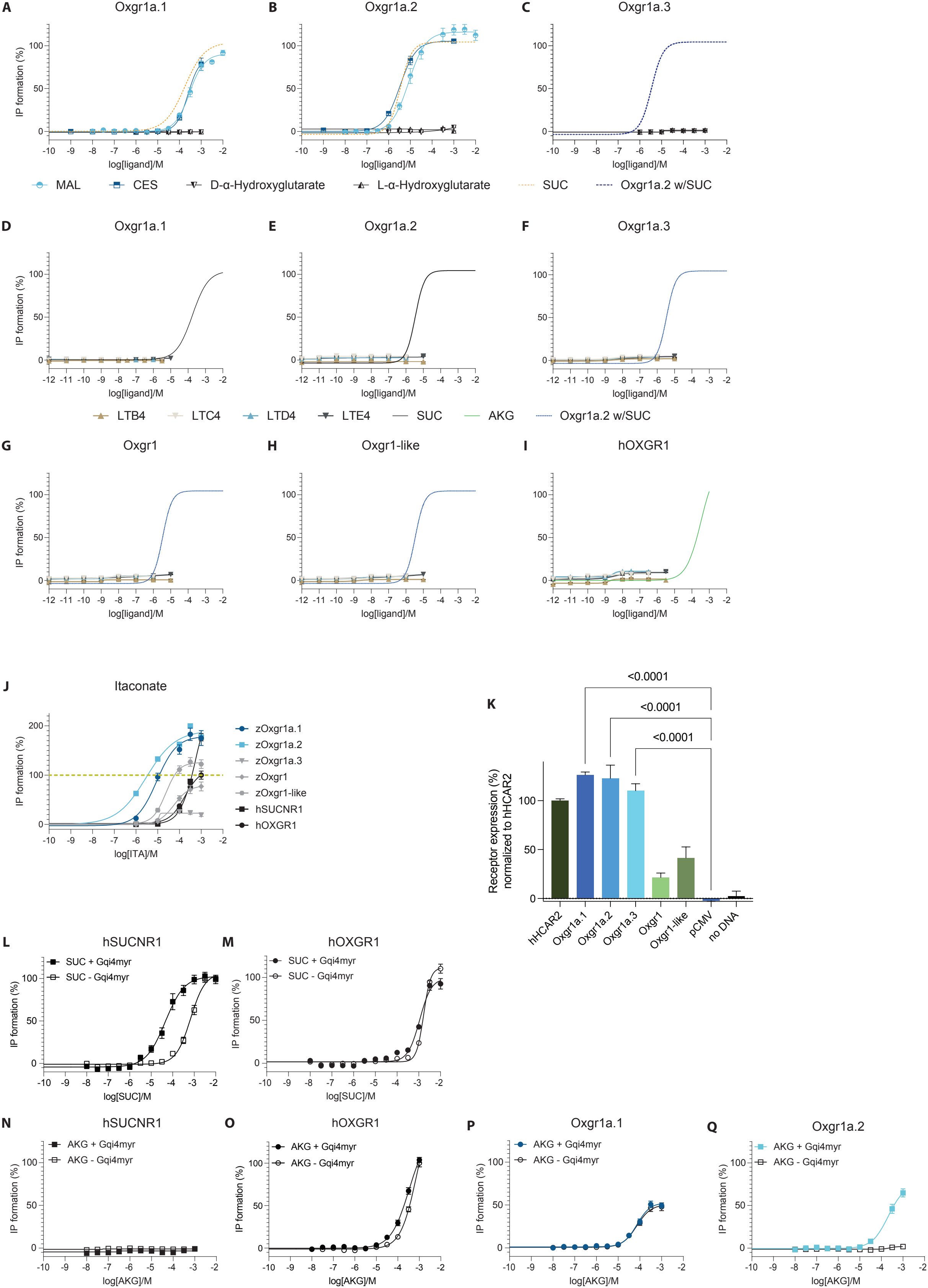
Expanded ligand profiling and coupling controls for zebrafish Oxgr1 paralogs. **(A and B)** Concentration–response curves for structurally related dicarboxylates in transiently transfected COS-7 cells expressing Oxgr1a.1 (A) or Oxgr1a.2 (B): maleate (MAL), cis-epoxysuccinate (CES), D-2-hydroxyglutarate (D-2HG, labeled D-α-hydroxyglutarate in the panel), and L-2-hydroxyglutarate (L-2HG, labeled L-α-hydroxyglutarate), measured by IP accumulation. **(C)** Oxgr1a.3 does not respond to succinate (SUC) in the IP assay; Oxgr1a.2 + SUC response is shown as a positive control (dashed). **(D to I)** Testing of leukotrienes (LTB_4_, LTC_4_, LTD_4_, LTE_4_) on Oxgr1a.1 (D), Oxgr1a.2 (E), Oxgr1a.3 (F), Oxgr1 (G), Oxgr1-like (H), and human OXGR1 (I). SUC and α-ketoglutarate (AKG) responses (where applicable) are shown as assay controls. **(J)** Concentration–response curves for itaconate (ITA) across zebrafish receptors and human SUCNR1 and OXGR1. **(K)** Cellular expression of the indicated receptors measured by ELISA. Within each experiment, 100% was defined as the mean hHCAR2 signal (positive control) and 0% as the mean of the two negative controls (empty vector, pCMV; and no DNA). Mean ± SEM, n = 3 independent experiments. Receptors were compared with pCMV by one-way ANOVA followed by Dunnett’s multiple comparisons test; exact adjusted *P* values are shown for Oxgr1a.1, Oxgr1a.2, and Oxgr1a.3. **(L to Q)** Coupling controls using the chimeric G protein Gqi4myr in the IP accumulation assay. SUC responses for human SUCNR1 (L) and human OXGR1 (M) ± Gqi4myr. AKG responses for hSUCNR1 (N) and hOXGR1 (O) ± Gqi4myr. AKG responses for Oxgr1a.1 (P) and Oxgr1a.2 (Q) ± Gqi4myr. Data are mean ± SEM from 3 independent experiments (dose–response panels).

**Fig. S3.**
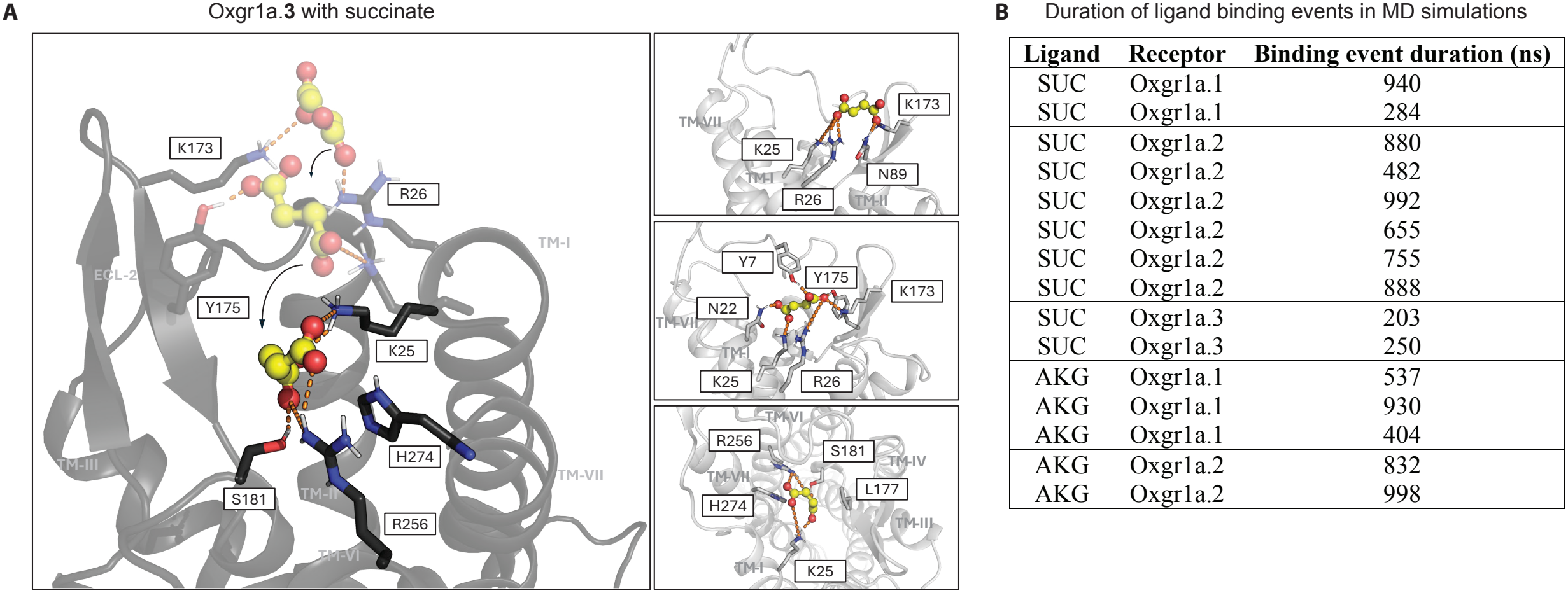
Oxgr1a.3 forms succinate-bound states in MD simulations despite lacking detectable signaling *in vitro*. **(A)** Representative snapshots along a binding trajectory of succinate in Oxgr1a.3 from an MD simulation. Earlier stages of the trajectory are shown with increasing transparency to illustrate ligand progression from the extracellular vestibule into the orthosteric pocket and engagement of the conserved arginine network. **(B)** Duration of individual ligand-binding events (ns) for SUC and AKG across receptors and trajectories. Binding events lasting < 200 ns, in which the ligand had not yet established stable contacts in the orthosteric pocket, were excluded.

**Fig. S4.**
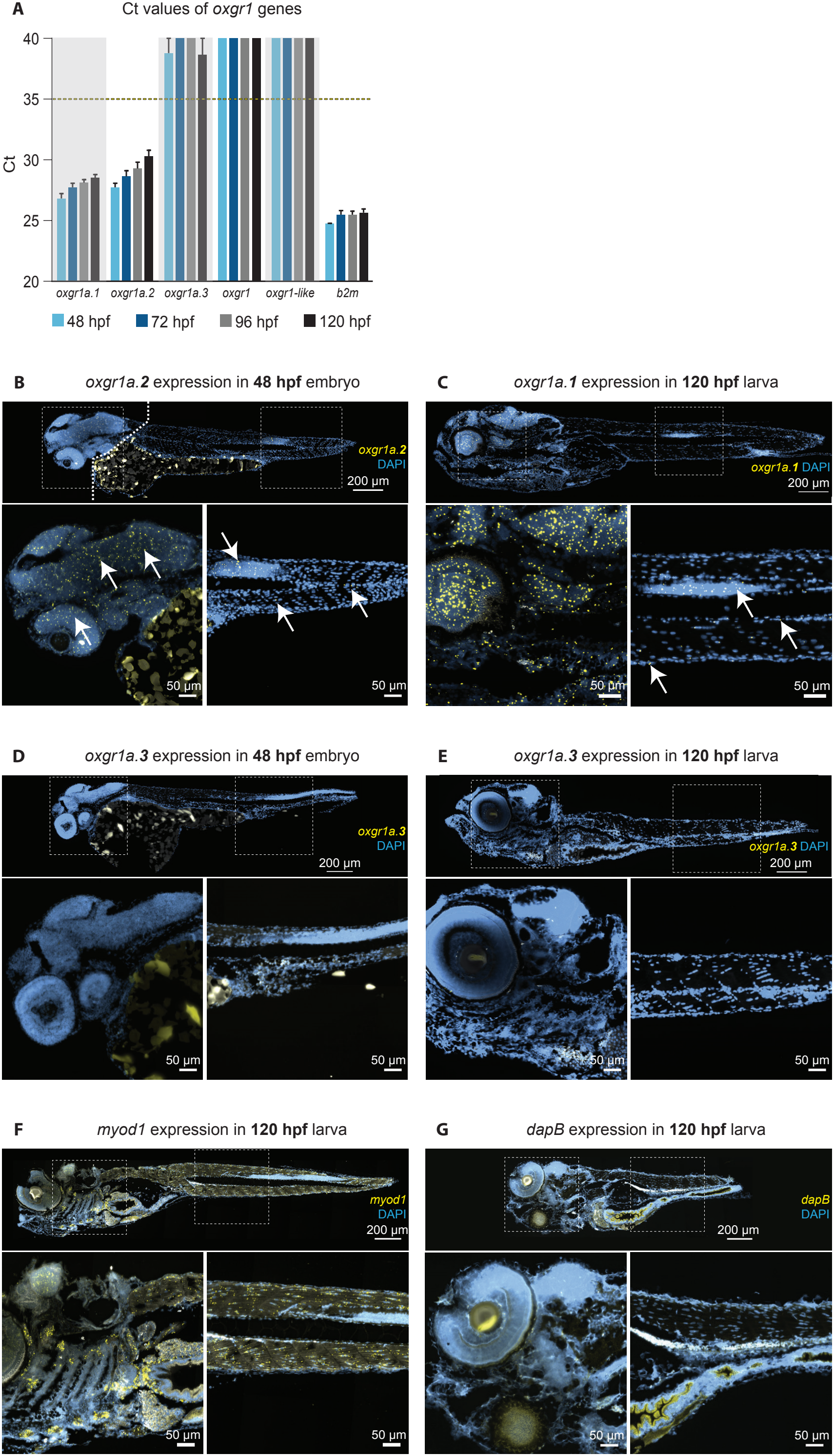
Developmental expression of *oxgr1a* paralogs in zebrafish embryos and larvae. **(A)** RT-qPCR Ct values for *oxgr1a.1*, *oxgr1a.2*, *oxgr1a.3*, *oxgr1*, and *oxgr1-like* across 48, 72, 96, and 120 hpf (dashed line indicates detection threshold); *b2m* is shown as a reference transcript. **(B and C)** Fluorescent *in situ* hybridization showing *oxgr1a.2* expression in a 48 hpf embryo (B) and *oxgr1a.1* expression in a 120 hpf larva (C). Boxed regions indicate higher-magnification views; arrows indicate representative signal. **(D and E)** *oxgr1a.3 in situ* hybridization at 48 hpf (D) and 120 hpf (E). **(F and G)** Control probes in 120 hpf larvae: *myod1* (positive control; F) and *dapB* (negative control; G). DNA is counterstained with DAPI. Scale bars as indicated.

**Fig. S5.**
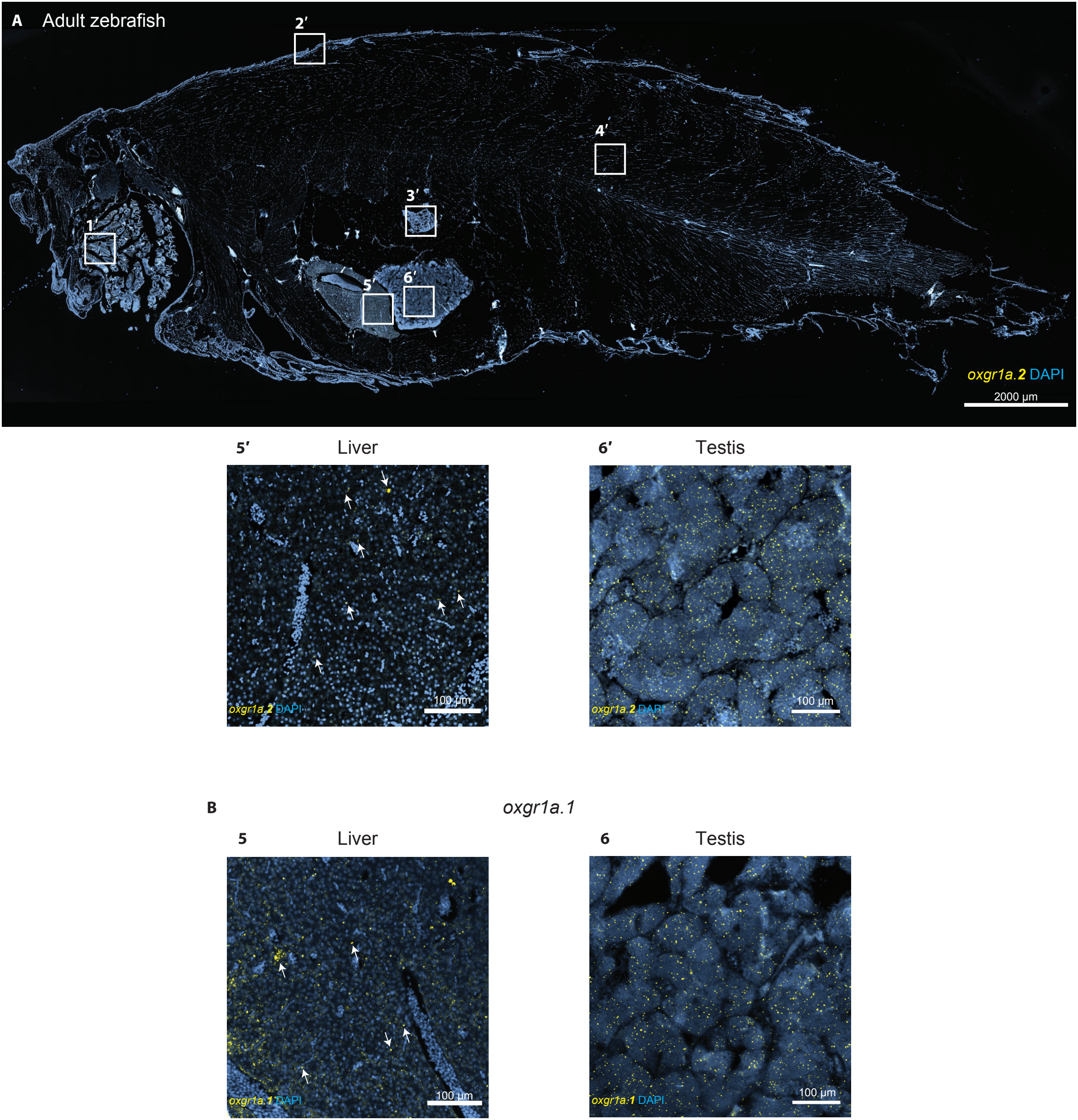
Additional adult tissue surveys show *oxgr1a.1* and *oxgr1a.2* signal in liver and testis. **(A)** Adult zebrafish sagittal section showing *oxgr1a.2* signal with boxed regions indicating tissues shown at higher magnification below. High-magnification views show representative *oxgr1a.2* signal in liver (*5′*) and testis (*6′*) (arrows indicate example signal puncta). **(B)** High-magnification views showing *oxgr1a.1* signal in liver (5) and testis (6) from adult sections (arrows indicate example signal puncta). DNA is counterstained with DAPI. Scale bars as indicated.

**Fig. S6.**
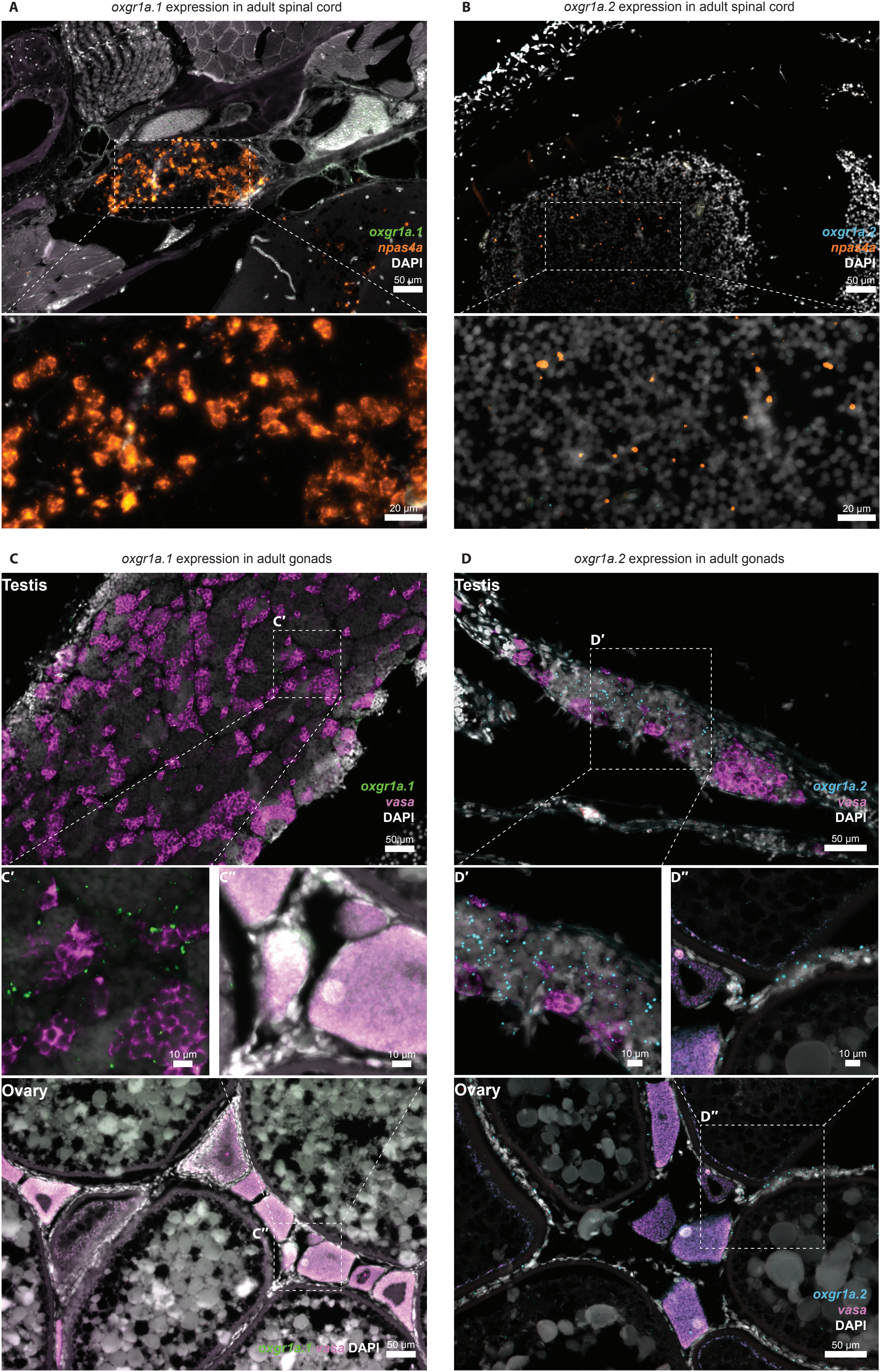
*oxgr1a* receptors are not detected in adult spinal cord neurons and show gonad- and cell type–restricted expression. **(A and B)** Multiplex RNAscope in adult spinal cord co-detecting *oxgr1a.1* (A) or *oxgr1a.2* (B) with the neuronal marker *npas4a*. No receptor signal is detected in *npas4a*+ neurons or in adjacent *npas4a*− cells under the same conditions. **(C and D)** Multiplex RNAscope in adult gonads co-detecting *oxgr1a.1* (C) or *oxgr1a.2* (D) with the germ-cell marker *vasa*. *oxgr1a.1* signal is detected in testis but not ovary, whereas *oxgr1a.2* signal is detected in both testis and ovary. In both tissues, receptor signal does not overlap with *vasa*+ germ cells, consistent with expression in non-germ cell populations. DNA is counterstained with DAPI. Scale bars as indicated.

**Fig. S7.**
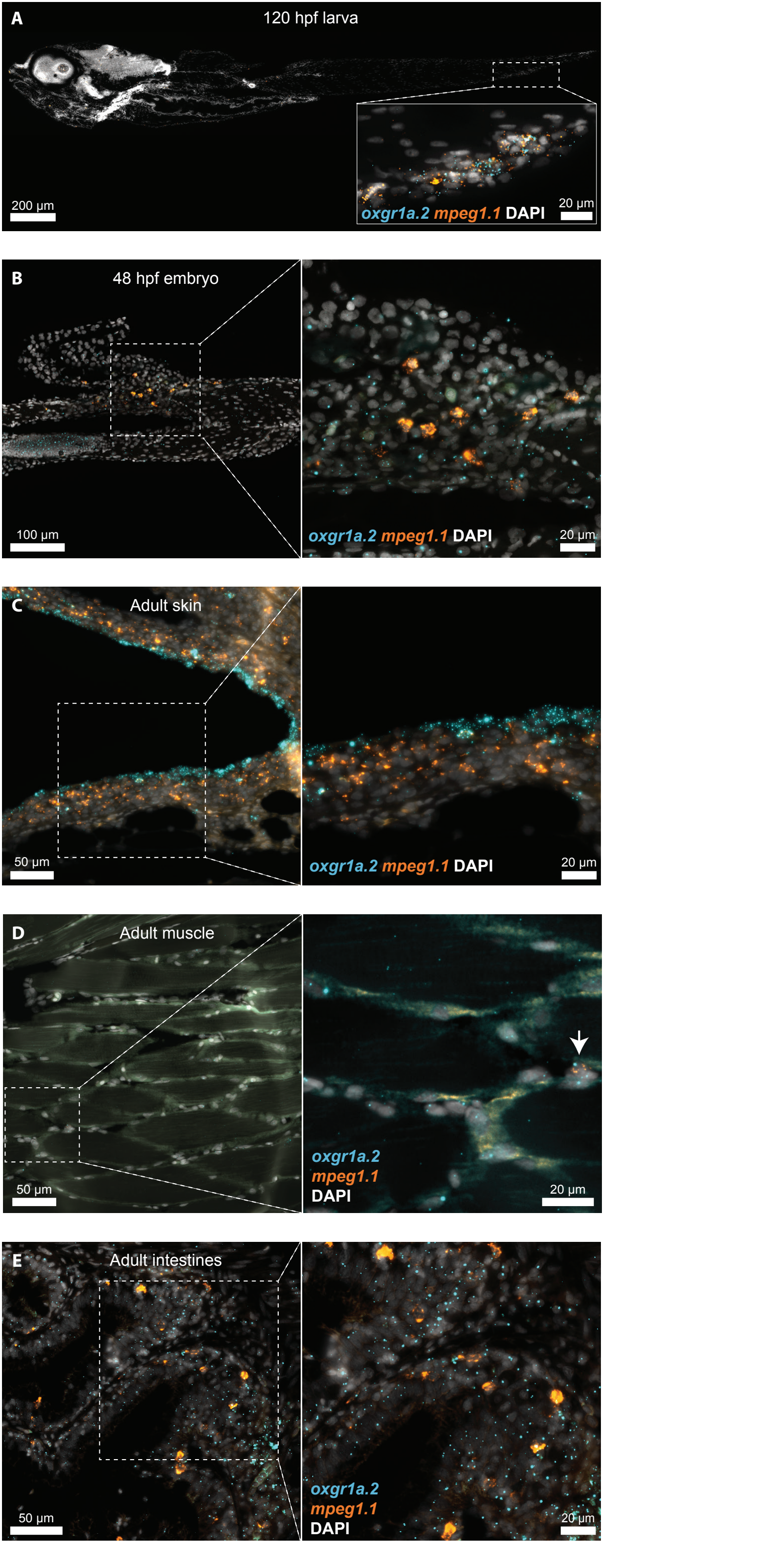
Developmental and adult co-detection of *oxgr1a.2* with the macrophage marker *mpeg1.1*. Multiplex RNAscope co-detecting *oxgr1a.2* (cyan) and *mpeg1.1* (orange) with DAPI nuclear counterstain (white) in zebrafish at the indicated stages and tissues. **(A)** 120 hpf larva showing occasional co-detection events, most prominently within the caudal hematopoietic tissue; inset shows a higher-magnification view of the boxed region. **(B)** 48 hpf embryo showing *mpeg1.1*+ cells with little to no overlap with *oxgr1a.2*; right panel shows a magnified view of the boxed region. **(C to E)** Adult tissues showing minimal co-detection of *oxgr1a.2* with *mpeg1.1* in skin (C), skeletal muscle (D; arrow indicates a rare adjacent/nearby signal), and intestine (E); right panels show magnified views of the boxed regions. Scale bars as indicated.

**Fig. S8.**
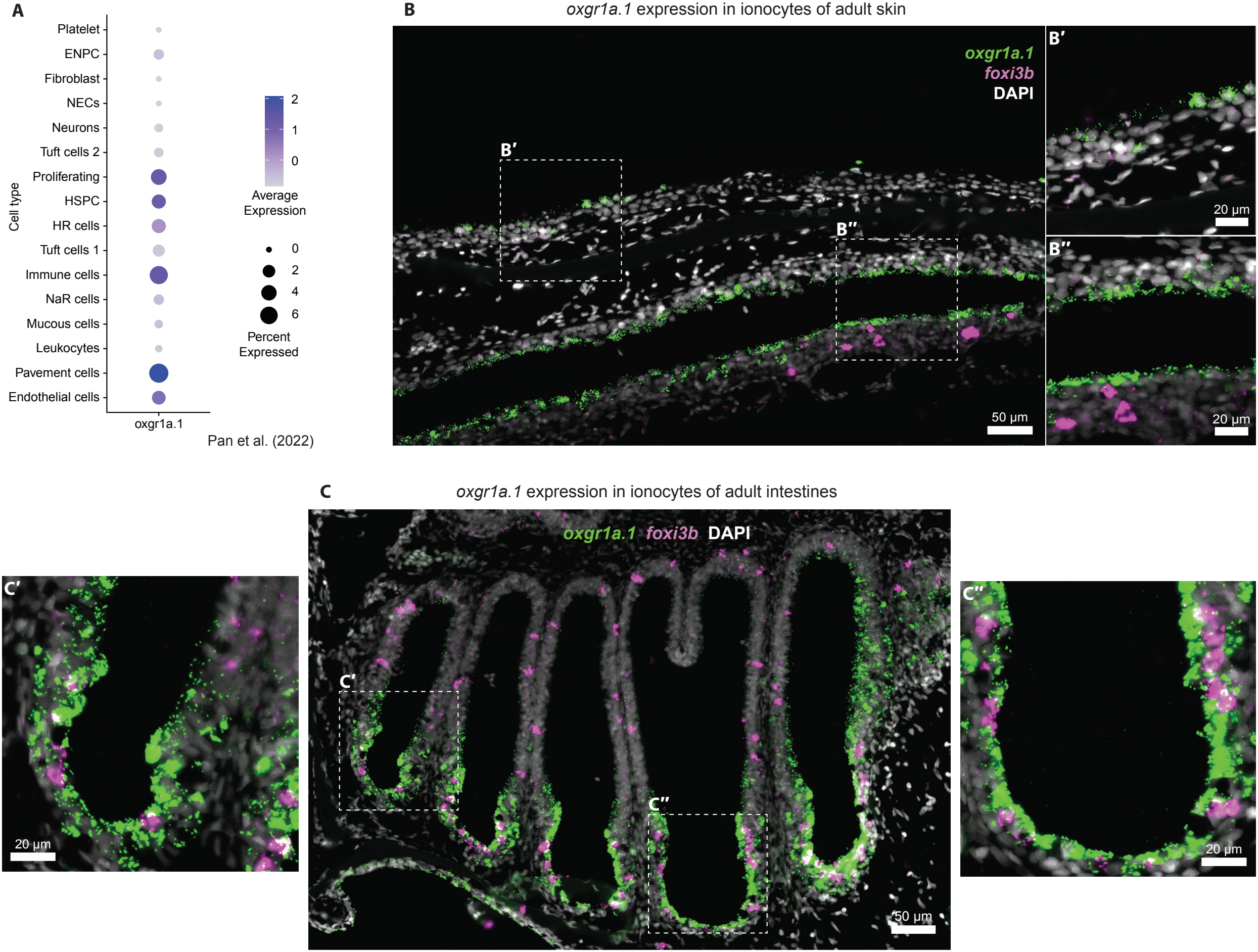
Cell-type prioritization and RNAscope validation of *oxgr1a.1* across ionocyte compartments. **(A)** Re-analysis of a published adult zebrafish gill scRNA-seq dataset (*20*) showing *oxgr1a.1* enrichment across annotated gill cell types (dot size, % cells expressing; color, average expression). **(B)** Multiplex RNAscope in adult skin co-detecting *oxgr1a.1* and the pan-ionocyte lineage marker *foxi3b* with DAPI counterstain. Boxed regions are shown at higher magnification (B′, B″). **(C)** Multiplex RNAscope in adult intestine co-detecting *oxgr1a.1* and *foxi3b* with DAPI counterstain. Boxed regions are shown at higher magnification (C′, C″). Scale bars as indicated.

**Fig. S9.**
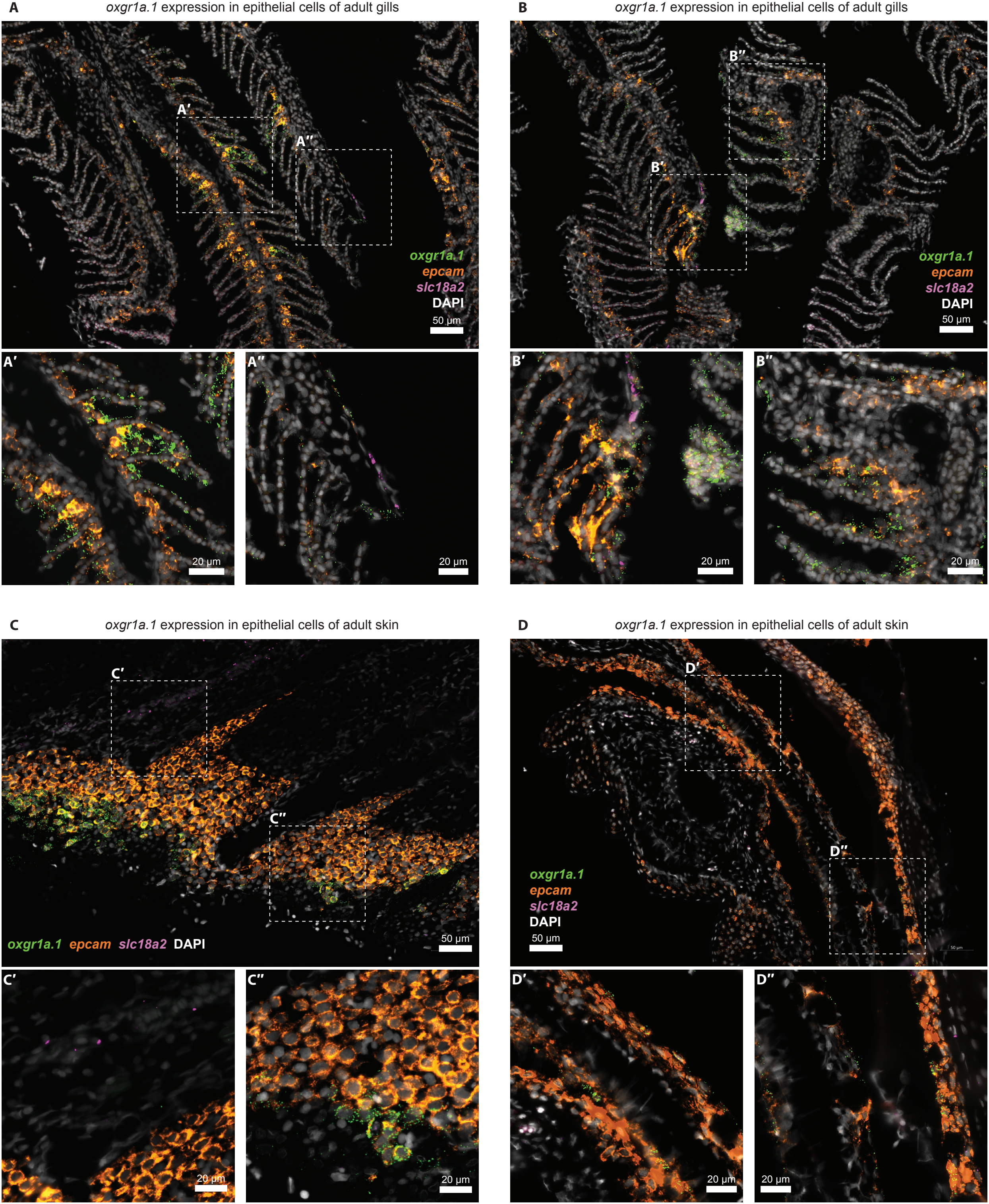
*oxgr1a.1* shows limited overlap with epithelial and neuroepithelial markers in adult gills and skin. **(A and B)** Multiplex RNAscope in adult gills co-detecting *oxgr1a.1* with the epithelial marker *epcam* and the neuroepithelial marker *slc18a2* (*vmat2*). Boxed regions indicate higher-magnification views. **(C and D)** Multiplex RNAscope in adult skin co-detecting *oxgr1a.1* with *epcam* and *slc18a2* (*vmat2*). Boxed regions indicate higher-magnification views. DNA is counterstained with DAPI. Scale bars as indicated.

**Fig. S10.**
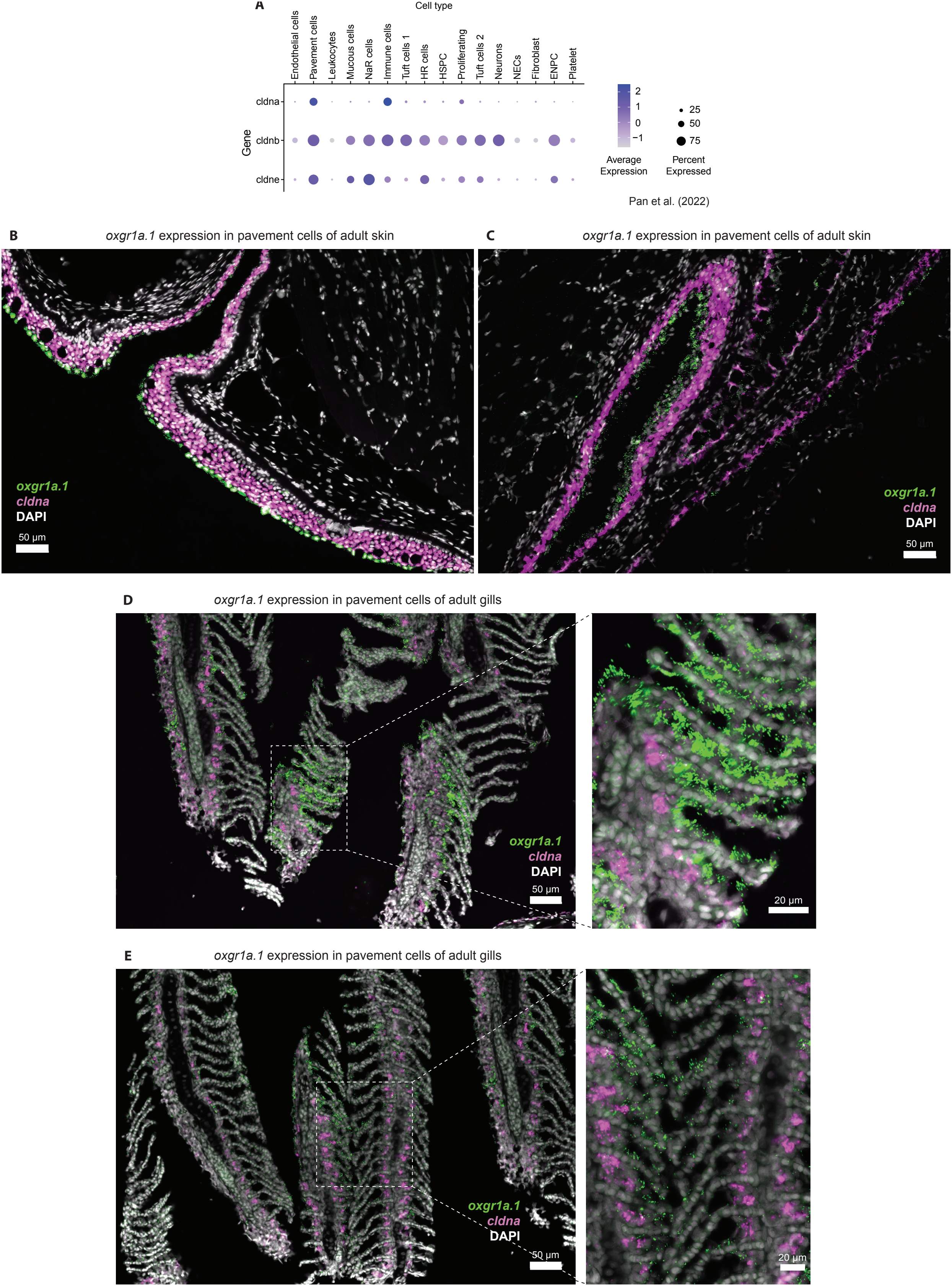
Testing pavement-cell candidates for *oxgr1a.1* expression in adult epithelia. **(A)** Re-analysis of a published adult zebrafish gill scRNA-seq dataset (*20*) showing expression of candidate pavement-cell markers (*cldna*, *cldnb*, and *cldne*) across annotated gill cell types (dot size, % cells expressing; color, average expression). **(B and C)** Multiplex RNAscope in adult skin co-detecting *oxgr1a.1* and the candidate pavement-cell marker *cldna*. **(D and E)** Multiplex RNAscope in adult gills co-detecting *oxgr1a.1* and *cldna*. Boxed regions indicate higher-magnification views. DNA is counterstained with DAPI. Scale bars as indicated.

**Fig. S11.**
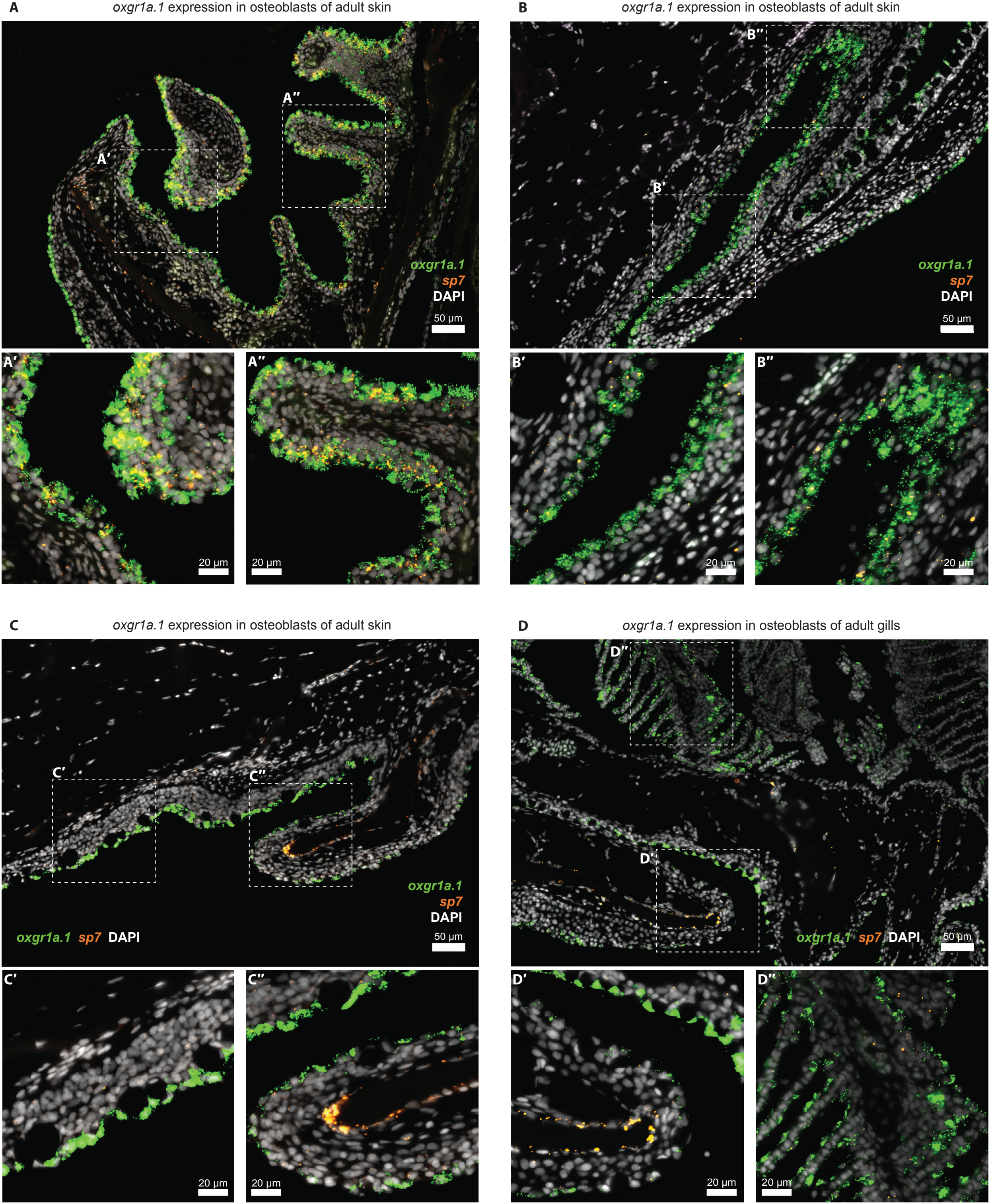
Variable spatial correspondence between *oxgr1a.1* and the osteoblast-lineage marker *sp7* in adult skin and gills. **(A to C)** Multiplex RNAscope in adult skin co-detecting *oxgr1a.1* and *sp7* (*osterix*) across sections/regions, illustrating fields in which *oxgr1a.1* puncta are adjacent to or overlap with *sp7*+ domains as well as fields showing minimal spatial correspondence under the same conditions. Boxed regions indicate higher-magnification views. **(D)** Multiplex RNAscope in adult gills co-detecting *oxgr1a.1* and *sp7*. Boxed regions indicate higher-magnification views. DNA is counterstained with DAPI. Scale bars as indicated.

**Fig. S12.**
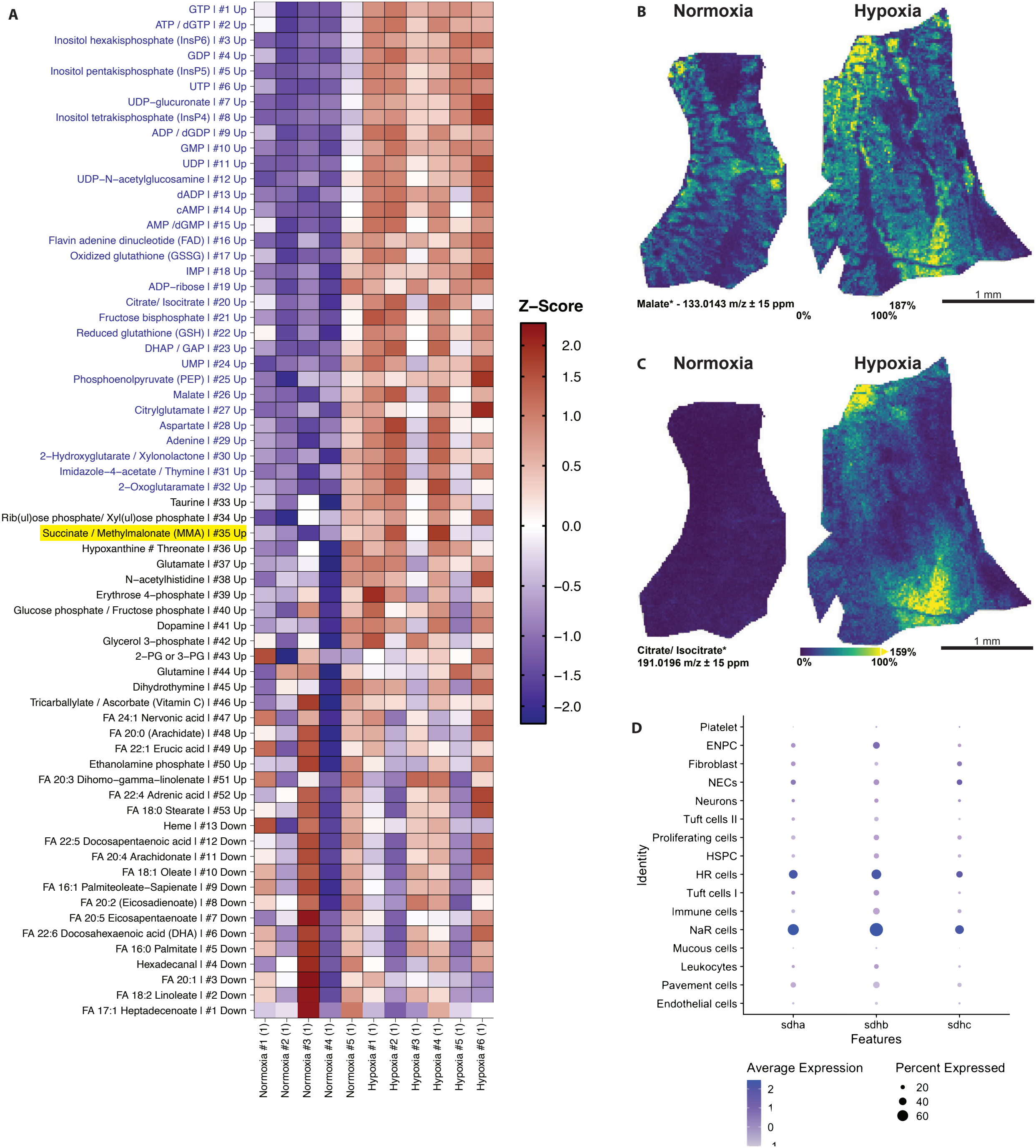
Hypoxia induces coordinated spatial metabolic remodeling in adult gills and ionocytes express succinate dehydrogenase subunits. **(A)** Heatmap of z-scored abundances for the top differentially regulated spatial metabolomics features in adult gills under normoxia versus hypoxia across biological replicates. The feature annotated as succinate/methylmalonate (MMA) is highlighted. **(B and C)** Representative spatial ion intensity maps for features showing hypoxia-associated enrichment with spatial patterns similar to succinate/MMA, including malate (B; m/z 133.0143 ± 15 ppm) and citrate/isocitrate (C; m/z 191.0196 ± 15 ppm) under normoxia and hypoxia. Color bars indicate relative intensity normalized to the normoxia maximum (100%); the value at the right indicates the hypoxia maximum expressed as a percentage of the normoxia maximum (e.g., 187%). **(D)** Re-analysis of a published adult zebrafish gill scRNA-seq dataset (*20*) showing expression of *sdha*, *sdhb*, and *sdhc* (succinate dehydrogenase/complex II subunits) across annotated gill cell populations (dot size, % cells expressing; color, average expression), highlighting enrichment in ionocyte populations. Scale bars as indicated.

## Materials and methods

### Animals

#### Zebrafish

Adult AB wild-type zebrafish were kept in a recirculating Tecniplast housing system under standard laboratory conditions. The water temperature was maintained at 28 °C, with a pH around 7 and a conductivity of 600 µS·cm^-1^. The fish were kept on a 14:10 light-dark cycle and fed twice daily with a mix of dry food and live brine shrimp. The density was set at a maximum of 5–10 mature fish per liter. Embryos were collected by natural spawning and grown in E3 medium (5 mM NaCl, 0.17 mM KCl, 0.33 mM CaCl_2_, and 0.33 mM MgSO_4_, adjusted to pH 7.5) at 28.5 °C. All procedures complied with institutional and national animal welfare guidelines.

All animal procedures were approved by the Danish Animal Experiments Inspectorate (Dyreforsøgstilsynet, license no. 2023-15-0201-01597) and performed in accordance with Danish national legislation and EU Directive 2010/63/EU. Experiments on larvae up to 5 days post-fertilization are not classified as animal experiments under this legislation. Zebrafish husbandry and experimental procedures were carried out at the University of Copenhagen.

### Sequence homology and phylogenetic analysis

The amino acid sequence of human SUCNR1 was used as a query in the NCBI Protein BLAST (Basic Local Alignment Search Tool), restricted to the Danio rerio taxon. The top 100 hits ranked by sequence similarity were retrieved and manually filtered to remove duplicates and pseudogenes, resulting in a curated list of 30 unique zebrafish protein sequences most closely related to human SUCNR1. These sequences, along with murine and rat SUCNR1 orthologs, were aligned using Clustal Omega, and a sequence homology-based phylogenetic tree was generated. Tree visualization and editing were performed using the iTOL v6 (Interactive Tree of Life) online tool (*26*).

### Cell culture and transfection

The COS-7 cell line (African green monkey kidney fibroblast-like cell line; CRL-1651, ATCC) was maintained in Dulbecco’s modified Eagle’s medium (DMEM; 21885025, Gibco™) supplemented with 10% fetal bovine serum (FBS; F7524, Sigma-Aldrich), 100 units·mL^-1^ penicillin, and 100 µg·mL^-1^ streptomycin (Substrate Department, UCPH) in a humidified incubator at 37 °C and 10% CO_2_. Cells were passaged at confluence twice a week by washing once with PBS (Substrate Department, UCPH) and trypsinization (25300054, Gibco™). pcDNA3.1-C-(k)DYK vector plasmids used for transfections were all from GenScript and are listed in table S1. The expression plasmid of chimeric G protein Gqi4myr has been previously described (*17*).

**table S1.** Vector plasmids used for transfections.

| Gene | Clone ID | Accession number |
|---|---|---|
| Dr-*oxgr1a.1* | ODa35128 | NM_001040383.1 |
| Dr-*oxgr1a.2* | ODa05194 | NM_001145625.1 |
| Dr-*oxgr1a.3* | ODa05211 | NM_001145628.1 |
| Dr-2-oxoglutarate receptor 1-like (LOC110438836) | ODa145046 | XM_021472197.1 |
| Dr-2-oxoglutarate receptor 1 (LOC569401) | ODa45735 | XM_009304802.2 |
| Hs-SUCNR1 | OHu09445 | NM_033050.6 |
| Mm-Sucnr1 | OMu08682 | NM_032400.2 |
| Hs-OXGR1 | OHu15641 | NM_080818.4 |
| Mm-Oxgr1 | OMu19305 | NM_001001490.3 |

### Inositol phosphate (IP) accumulation assay

COS-7 cells (CRL-1651, ATCC) were seeded at 20,000–30,000 cells per well in poly-D-lysine–coated (P7886-10MG, Sigma-Aldrich) 96-well plates. Cells were transfected the next day using the calcium phosphate precipitation method (*27*) with enhanced efficiency via chloroquine treatment (*28*). Briefly, 25 µg of receptor plasmid per 96-well plate, or 25 µg of receptor plasmid together with 25 µg of Gqi4myr plasmid where indicated, was mixed with TE buffer (10 mM Tris-HCl and 1 mM EDTA; Substrate Department, UCPH) and calcium chloride (0.25 M; C5670, Sigma-Aldrich), and the mixture was added dropwise to 2× HBS (HEPES buffered saline; Substrate Department, UCPH) while gently vortexing. After a 45-minute incubation at room temperature, the DNA/HBS suspension was added to DMEM (21885025, Gibco™) containing 10% FBS (F7524, Sigma-Aldrich), penicillin-streptomycin (Substrate Department, UCPH), and 0.06 mg·mL-1 chloroquine (C6628, Sigma-Aldrich). The medium was then removed and 100 µL of this transfection mixture was added to each well, corresponding to approximately 0.22 µg of each construct per well. The amount of receptor plasmid was identical with and without Gqi4myr; empty vector was not added to equalize total DNA. Cells were incubated for 5 h at 37 °C and 10% CO_2_, after which the transfection medium was replaced with fresh medium containing [³H]-myo-inositol (5 µCi·mL-1; NET114A005MC, Revvity) and incubated overnight to allow its incorporation into phosphoinositides. The next day, cells were washed with 200 µL/well of HBSS (14025050, Gibco™) and incubated in 100 µL/well HBSS supplemented with lithium chloride (10 mM; 310468, Sigma-Aldrich) to inhibit the activity of inositol monophosphatases. Ligands were added at the desired concentrations (1–5 µL/well), ensuring a final DMSO concentration below 1%, and incubated for 2.5 hours at 37 °C. Following stimulation, the medium was removed, and cells were lysed with 40 µL/well of ice-cold 10 mM formic acid (06473, Sigma-Aldrich) and incubated on ice for 30 minutes. Lysates (35 µL/well) were transferred to a white opaque 96-well plate preloaded with 60 µL/well of poly-L-lysine–coated YSi SPA beads (1:7 diluted in Milli-Q H₂O; RPNQ0010, Revvity). Plates were sealed, shaken for 10 minutes, centrifuged at 1500 rpm for 5 minutes, and incubated at room temperature for ≥4 hours before radioactivity was measured using a Microbeta2 plate counter (PerkinElmer). Measurements were performed in duplicate. For each biological replicate (assay run), data were normalized by setting the response to the highest concentration of succinate as 100% and the vehicle (water or DMSO) as 0% for each receptor, except OXGR1. For receptors or ligands with low signal, 100% was defined using the succinate response from Oxgr1a.2 or the same receptor if it responded better to succinate than to other ligands. Normalized values from multiple runs were averaged and reported as mean ± SEM. The following compounds (all from Merck) were used as ligands: succinate (14160), α-ketoglutarate (75892), maleate (63260), itaconate (93598), and cis-epoxysuccinate (FLUH99C7599E).

### ELISA-based detection of FLAG-tagged receptor expression in fixed cells

Receptors were transiently expressed in COS-7 cells (CRL-1651, ATCC) as described above. Expression of FLAG-tagged proteins was assessed using an enzyme-linked immunosorbent assay (ELISA) on fixed, non-permeabilized cells. Cells were washed with TBS and fixed in 3.7% formaldehyde for 10 min. After three washes, cells were blocked with 2% BSA (12659-M, Merck) in TBS for 30 min at room temperature. Primary antibody (anti-FLAG M2, #F1804, Sigma; 1:1250 in 1% BSA) was applied for 90 min, followed by TBS washes and incubation with HRP-conjugated goat anti-mouse secondary antibody (#31430, Thermo Fisher Scientific; 1:1000 in 1% BSA) for 1 h. After three washes, TMB Plus 2® substrate (4395A, Kementec) was added for 5 min, and the reaction was stopped with 0.2 M sulfuric acid (258105, Sigma-Aldrich). Absorbance was read at 450 nm using a CLARIOstar Plus plate reader (BMG Labtech).

### Site-directed mutagenesis

Point mutations were introduced using the QuikChange (Agilent) site-directed mutagenesis method. Mutagenic primers were designed using Agilent’s online tool and ordered desalted at a 0.01 µmol scale from TAG Copenhagen A/S. PCR reactions (50 µL) were prepared using Pfu polymerase (M7741, Promega), dNTPs, and 50 ng of the template plasmid, with 10 µM forward and reverse primers. PCR was performed with an initial denaturation step at 95 °C for 5 min, followed by 18 cycles of 95 °C for 30 sec, 63 °C for 1 min, and 68 °C for 14 min, and a final extension step at 68 °C for 10 min. PCR products were digested with DpnI (R0176S, New England Biolabs) for 1 h at 37 °C to remove methylated template DNA, then 10 µL was transformed into 100 µL XL1-Blue competent cells (200249, Agilent) by heat shock (42 °C for 90 s). After recovery in LB medium (Substrate Department, UCPH), cells were plated on antibiotic-selective agar and incubated overnight. Single colonies were picked, grown in LB medium, and plasmid DNA was extracted using the NucleoBond™ Xtra Midi kit (740410.100, Macherey-Nagel™). Samples were sent for Sanger sequencing using T7 (forward) and Bovine growth hormone terminator (BGH, reverse) primers via Eurofins Genomics. Mutations were confirmed using the Benchling platform. DNA was quantified using a NanoDrop One (Thermo Scientific) and diluted to a concentration of 1 µg·µL-1 for downstream applications. Primers used for mutagenesis and Sanger sequencing are listed in table S2.

**Table S2.**
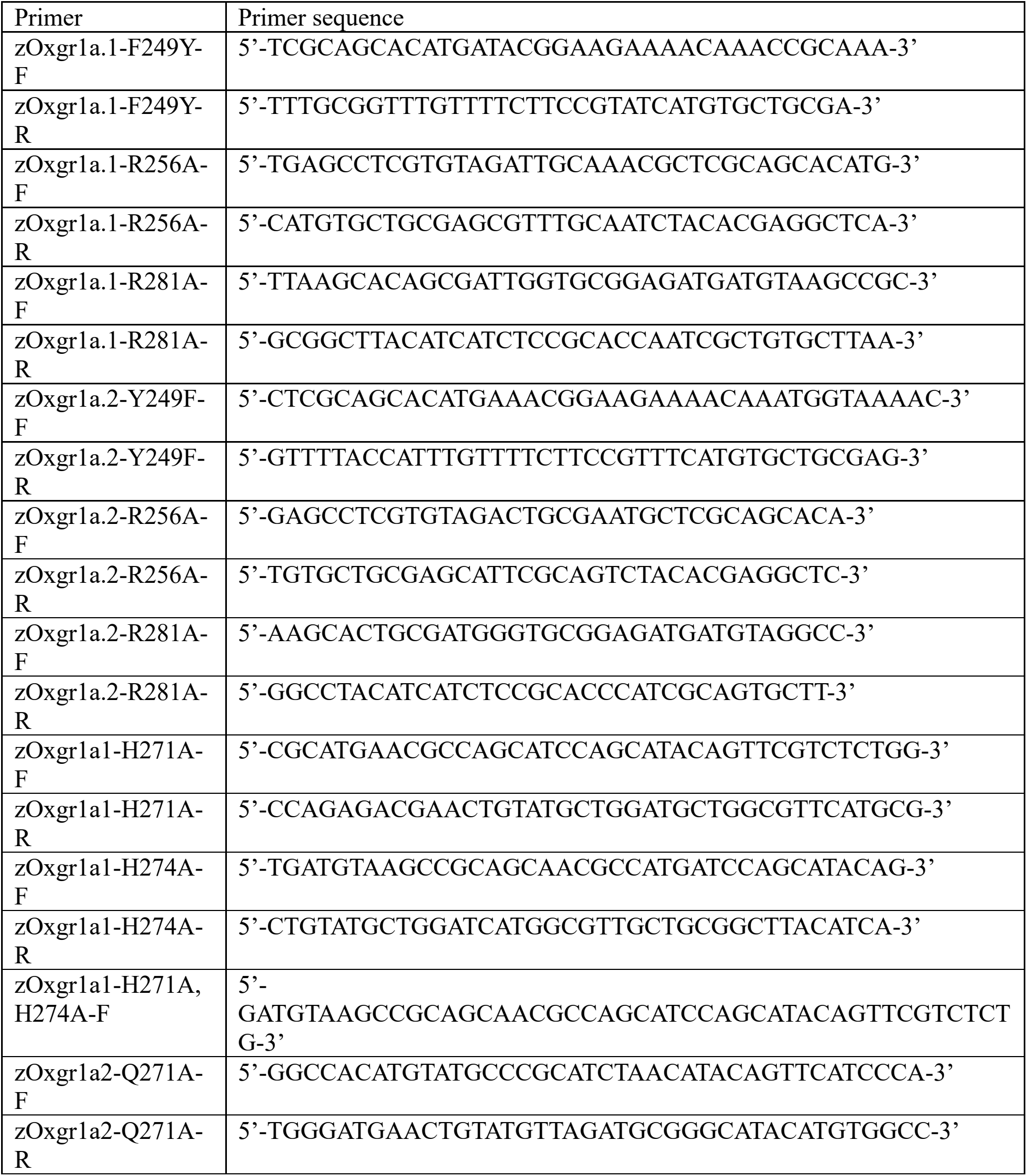
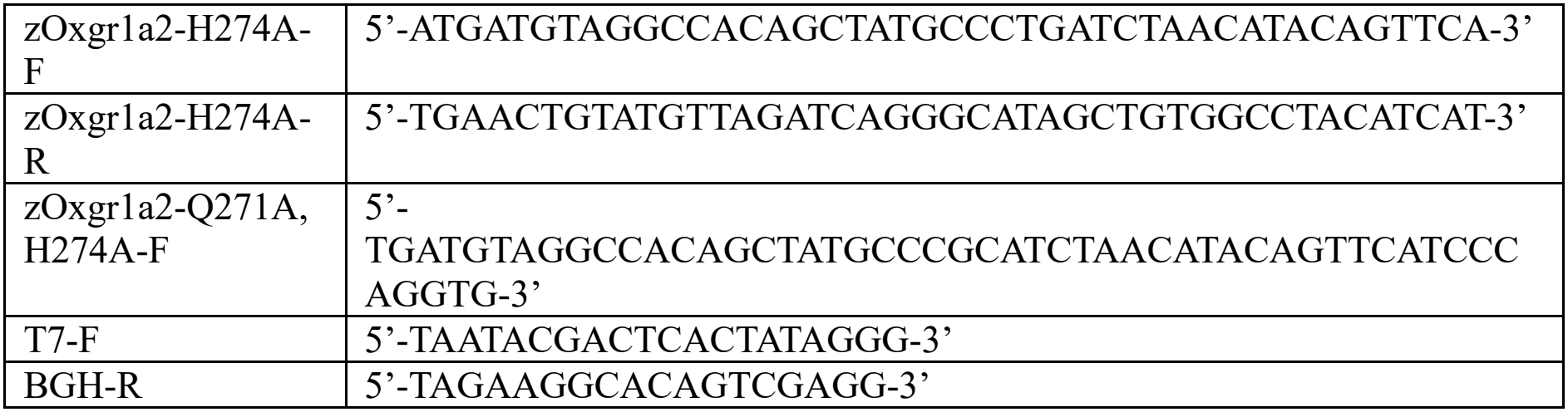
A list of primers used for mutagenesis and Sanger sequencing.

### Reverse-transcription PCR

Total RNA was extracted using either the RNeasy® Mini (74104, Qiagen) or RNeasy® Micro (74004, Qiagen) kit, and 500 ng was reverse transcribed using the iScript™ cDNA Synthesis Kit (1708890, Bio-Rad), following the manufacturer’s instructions. The resulting cDNA was diluted 1:5 in nuclease-free water before use. qPCR was performed using PrecisionPLUS SYBR Green qPCR Master Mix (Z-PPLUS-SY-1ML, Primerdesign) on a LightCycler® 480 II system (Roche). Each 12 µL reaction contained 6 µL 2× SYBR Master Mix, 0.12 µL each of forward and reverse primers (final concentration 1 µM), 3.76 µL nuclease-free water, and 2 µL diluted cDNA. Thermal cycling conditions were: 95 °C for 2 min, followed by 45 cycles of 95 °C for 15 s and 60 °C for 1 min. Reactions were performed in technical triplicate for each of three biological replicates. Cq values were determined using the second-derivative maximum method, and transcript abundance is expressed as ΔCq relative to the reference gene. A list of primers used for reverse-transcription qPCR is given in table S3.

**Table S3.**
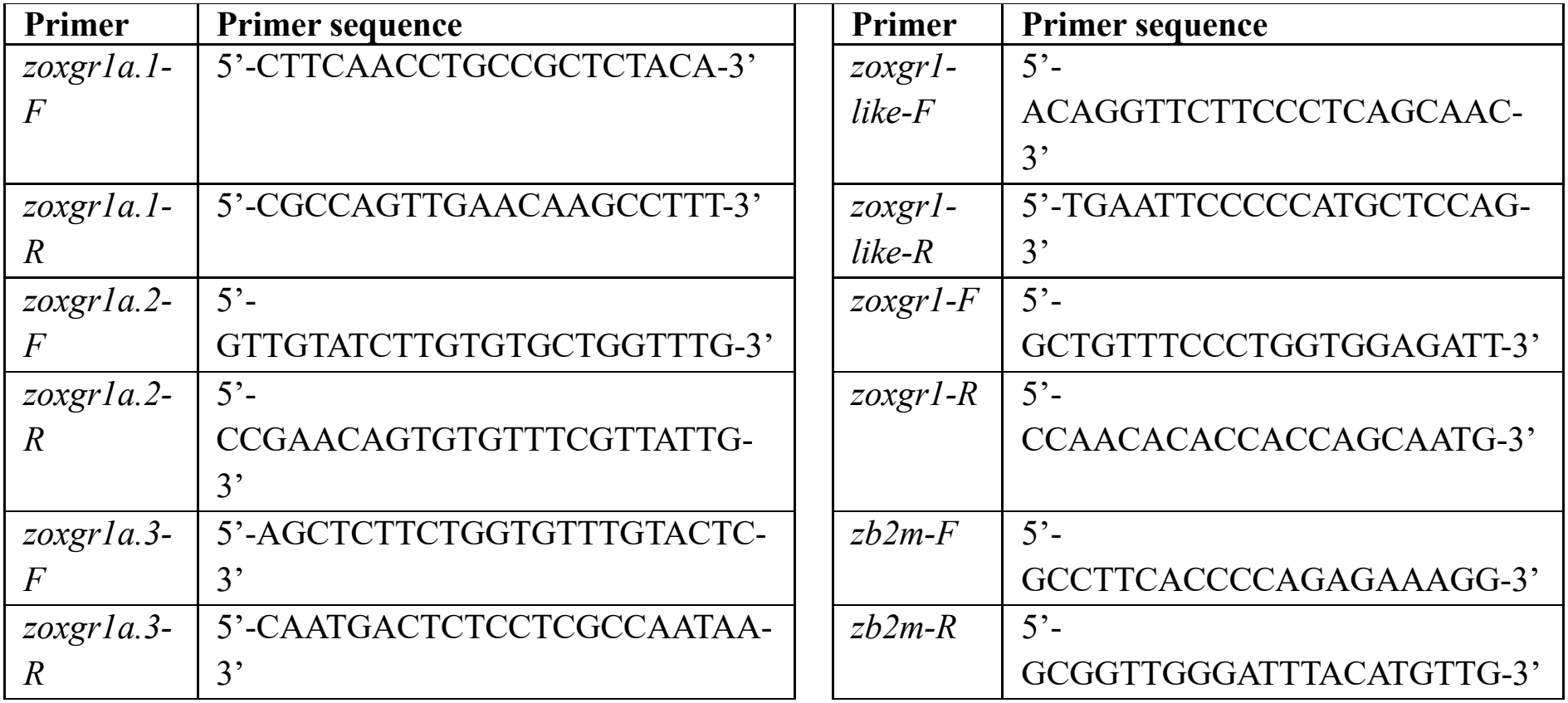
A list of primers used for reverse-transcription qPCR.

### In situ hybridization (RNAscope and BaseScope)

Zebrafish larvae were fixed in 4% paraformaldehyde for 1–2 days at 4 °C. Fixed specimens were stored in PBS before tissue processing (quick program) in Excelsior AS (Thermo Scientific) and paraffin embedding. Whole adult zebrafish were fixed in 4% paraformaldehyde for 7–8 days at 4 °C and then decalcified in 0.5 M EDTA (pH 8.0) (AM9261, Thermo Fisher Scientific) for 10 days at room temperature. Adult tissues were stored in PBS before tissue processing (standard program) in Excelsior AS (Thermo Scientific) and paraffin embedding. 5-µm sections were cut using a microtome (Epredia™ HM 355S, Thermo Fisher Scientific) and mounted onto Superfrost™ Plus Adhesion Slides (Epredia™). Slides were kept at 4 °C for up to 2 weeks. Paraffin sections from larval and adult zebrafish were processed using either the RNAscope™ Multiplex Fluorescent Detection Kit v2 (323110, Bio-Techne) or the BaseScope™ Reagent Kit v2 RED (323900, Bio-Techne), following the manufacturer’s protocol with minor optimizations. Slides were baked at 60 °C for 1 h, deparaffinized in xylene (28973.363, VWR Chemicals) and graded ethanol, subjected to hydrogen peroxide treatment (10 min), target retrieval (5 min for larvae, 15 min for adults), and treated with protease (15 min for larvae, 30 min for adults). Hybridization was performed using gene-specific probes (2 h), followed by a series of amplification steps. Fluorescent detection was achieved with TSA-conjugated fluorophores from Akoya Biosciences (Opal 520, FP1487001KT; Opal 570, FP1488001KT; Opal 690, FP1497001KT; Opal 780, FP1501001KT), and nuclei were counterstained with DAPI. RNAscope™ probes used for in situ hybridization were the following (all from Bio-Techne): Dr-*oxgr1a.1* (1228111-C1), Dr-*oxgr1a.2*-O2 (1319671-C1), Dr-*oxgr1a-3* (1194561-C1), Dr-*mpeg1.1* (536171-C3), Dr-*foxi3b* (1298321-C2), Dr-*slc12a10.2* (1298331-C3), Dr-*trpv6* (1298311-C4), Dr-*atp6v1aa* (1072461-C2), Dr-*slc18a2* (468491-C2), Dr-*cldna* (840351-C2), Dr-*epcam* (843961-C3), Dr-*myod1* (481231-C3), Dr-*sp7* (438991-C4), Dr-*myog* (895021-C2), Dr-*col5a1* (1003331-C2), Dr-*npas4a* (471941-C2), Dr-*vasa* (407271-C3), and Negative Control Probe-DapB (310043). The following BaseScope™ probes were used: BA-Dr-*oxgr1a.1*-3zz-st (1212621-C1), BA-Dr-*oxgr1a.2*-3zz-st (1212611-C1), BA-Dr-*myod1*-E1E2 (1246081-C1), and DapB-3ZZ (700151).

Imaging was performed under standardized conditions across all samples using a Zeiss Axio Observer inverted widefield microscope equipped with a Colibri LED illumination system and an Axiocam 702 mono camera. Images were acquired using the following objectives: 5× EC Plan-Neofluar (NA: 0.16, WD: ∼18.5 mm), 10× EC Plan-Neofluar (NA: 0.30, WD: ∼5.2 mm), and 20× Plan-Apochromat (NA: 0.80, WD: 0.55 mm). The system was controlled via ZEN 3 software.

### Induced hypoxia in adult zebrafish

Adult AB wild-type zebrafish were divided into normoxia and hypoxia groups (n = 6 per group). Hypoxia was induced by placing fish in a tank with a custom 3D-printed insert that maintained them approximately 4 cm below the water surface, wrapped with Parafilm to limit gas exchange. Nitrogen gas was infused into the tank through the film, and dissolved oxygen was gradually reduced to 10% air saturation over 30 minutes. Oxygen levels were continuously monitored using a fiber-optic oxygen meter (Fibox 3, PreSens Precision Sensing GmbH) and maintained near 10% for the duration of the experiment (8.5 hours total). Normoxic controls were maintained under standard conditions. Both tanks were kept at room temperature, but the water temperature dropped from 25 °C to 20 °C over the first 3 hours and remained stable thereafter. At the end of the exposure period, fish were euthanized by immersion in ice-cold water for 5 minutes. Gills were dissected, embedded in 2% carboxymethylcellulose (CMC; C4888, Sigma-Aldrich), and stored at –70 °C for further analysis.

### Spatial metabolomics

Cryosections with a thickness of 10 µm were cut, mounted onto conductive IntelliSlides (Bruker Daltonics, Bremen, Germany), and dried in a vacuum desiccator at room temperature for 30 minutes prior to matrix application. The 1,5-diaminonaphthalene hydrochloride (1,5-DAN) matrix was prepared as previously described (*29*): 39.5 mg of 1,5-DAN was dissolved in 500 µl of 1 M HCl and 4 mL of distilled water, followed by the addition of 4.5 mL of ethanol after sonication.

Matrix deposition was carried out using an HTX M3+-Sprayer™ (HTX Technologies) at a flow rate of 0.08 mL/min, a nozzle temperature of 70 °C, and a nozzle velocity of 1200 mm/min. MALDI-MSI was performed on a timsTOF fleX MALDI mass spectrometer (Bruker Daltonics, Bremen, Germany) in negative ion mode, covering an m/z range of 80–900, with a spatial resolution of 20 µm and a laser frequency of 10 kHz. On-line calibration was performed using several metabolite and matrix m/z peaks, and external calibration was conducted with red phosphorus.

Mass spectrometry images were acquired with FlexImaging 7.0 software (Bruker). Data analysis was performed using SCiLS Lab 2025b (Bruker) without denoising, applying root-mean-square normalization. Spectral data and regions of interest were exported to MetaboScape 2025 (Bruker), where m/z values were annotated against a custom database with a mass accuracy of ±10 ppm. Differential abundance between conditions was tested per feature using a linear model on root-mean-square-normalized, log2-transformed region-aggregated intensities, contrasting hypoxia with normoxia (n = 6 hypoxic and 5 normoxic gill sections). P values were adjusted across the 66 annotated features by the Benjamini–Hochberg procedure, and features with an adjusted P < 0.05 were considered significant.

### Computational analysis Receptor and ligand preparation

Receptor structures of Oxgr1a.1, Oxgr1a.2, and Oxgr1a.3 were predicted with AlphaFold (*30*) using ColabFold (*31*). Protein preparation, ligand preparation, system setup, and molecular dynamics (MD) simulations were performed using Schrödinger Release 2025-1 modules (Schrödinger, LLC, New York, NY, 2025). Protein Preparation Workflow (*32*) was used to cap GPCR chain termini with neutral acetyl (ACE) and methyl amide (NMA) groups, to add hydrogen atoms, to assign bond orders, to optimize hydrogens with PROPKA at pH 7.4, and to minimize all atoms up to 0.3 Å of convergence using the OPLS4 force field (*33*). Ligands (succinate, SUC; α-ketoglutarate, AKG) were parametrized with the Force Field Builder module to update OPLS4 and prepared with the LigPrep module. At physiological pH (7.4), the carboxylic groups of SUC (pKa values 4.2 and 5.6) and AKG (pKa values 3.5 and 4.5) are deprotonated and thus were modeled in their deprotonated forms during the MD simulations.

### System setup

Ten ligands were randomly placed at least 35 Å from the extracellular vestibule. The System Builder module was used to prepare an orthorhombic simulation box that included the prepared ligands above the receptor embedded in a pre-equilibrated membrane (300 K) palmitoyl-oleoyl-phosphatidylcholine (POPC) bilayer, with a 10 Å solvent buffer in each direction from the solute. The receptors were aligned with the humanized rat succinate receptor (PDB: 6RNK) (*34*) membrane allocation from the OPM database alignment (*35*). NaCl salt ions were added to emulate physiological conditions (0.15 M), and extra sodium ions were added to neutralize the systems (5, 8, and 9 sodium ions for Oxgr1a.1, Oxgr1a.2, and Oxgr1a.3, respectively). The systems were completed with the addition of TIP3 water molecules and a 0.15 M Na+/Cl- ion mixture. The final systems were approximately 70 × 98 × 113 Å with 79,574 atoms and 163 POPC molecules for Oxgr1a.1 with succinate; 70 × 104 × 134 Å with 100,979 atoms and 180 POPC molecules for Oxgr1a.2 with succinate; 68 × 90 × 114 Å with 71,837 atoms for Oxgr1a.3 with succinate; 71 × 99 × 116 Å with 82,784 atoms for Oxgr1a.1 with α-ketoglutarate; and 71 × 106 × 138 Å with 106,362 atoms for Oxgr1a.2 with α-ketoglutarate. The customized OPLS4 force field was used in all simulations.

### Molecular dynamics

Each system was equilibrated using a modified version of the membrane relaxation protocol available in the Desmond Molecular Dynamics module (*36*), in which the membrane system undergoes a series of Brownian dynamics simulations under NVT and NPγT ensembles with restraints on the solute and the membrane heavy atoms and a gradual increase in temperature from 10 K to 300 K. In contrast to the standard protocol, the final equilibration phase was extended and refined through a series of twelve 5-ns steps of NVT simulations, during which the temperature was gradually increased from 300 K to 310 K and positional restraints on the protein backbone (excluding hydrogens) were progressively reduced from 5.0 to 0.5 kcal·mol⁻¹·Å⁻² (table S4). Restraints on the ligand heavy atoms in the solute were maintained at 10.0 kcal·mol⁻¹·Å⁻². All positional restraints were released for a final 0.1 ns equilibration at 310 K. However, to prevent ligand displacement into the intracellular space, new harmonic distance restraints were applied between the ligand center of mass and Cα of ASP 178 in Oxgr1a.1, SER 177 in Oxgr1a.2, and LEU 177 in Oxgr1a.3, with a flat-bottom potential of 50 Å and a penalty of 250 kcal·mol⁻¹·Å⁻² beyond this threshold. The final frame was chosen for production runs, which were performed in the NPγT ensemble at 310 K with 1.01325 bar of pressure for 1 µs. Each receptor–ligand combination was simulated 10 times with different seeds, giving 10 µs per combination and 50 µs across the five systems. Trajectories were visualized using Maestro and VMD (version 1.9.4a57, (*37*)). Ligands that remained continuously within 5 Å of any receptor residue for longer than 200 ns were considered ligand binding events. Figures were generated with PyMOL (version 3.0.0, Schrödinger, LLC).

**Table S4.** Incremental temperature increases and stepwise reductions of protein backbone restraints during final equilibration steps modified from the default Maestro membrane relaxation protocol

| **Step** | 1 | 2 | 3 | 4 | 5 | 6 | 7 | 8 | 9 | 10 | 11 | 12 | 13 |
|---|---|---|---|---|---|---|---|---|---|---|---|---|---|
| **Temp (K)** | 300 | 302 | 302 | 304 | 304 | 306 | 306 | 308 | 308 | 309 | 309 | 310 | 310 |
| **Force constant (kcal·mol<sup>-1</sup>·Å<sup>-2</sup>)** | 5.0 | 5.0 | 4.0 | 4.0 | 3.0 | 3.0 | 2.0 | 2.0 | 1.0 | 1.0 | 0.5 | 0.5 | 0 |
| **Time (ns)** | 5 | 5 | 5 | 5 | 5 | 5 | 5 | 5 | 5 | 5 | 5 | 5 | 0.1 |

### Image analysis (RNAscope puncta quantification)

RNAscope images (CZI) were processed in Fiji/ImageJ using custom macros incorporating Bio-Formats for import and Cellpose for nuclear segmentation (*38*). Files were imported using the Bio-Formats Windowless Importer, and a maximum-intensity Z-projection was generated for downstream processing. Nuclei were segmented using the Cellpose Fiji wrapper (cyto3 model, 2D), and border-touching labels were removed. Nuclear label masks were expanded using CLIJ2 label dilation with a 20-pixel radius to define a perinuclear quantification region, and expanded labels were converted to ROIs in the ROI Manager. The Fiji macros used for segmentation and puncta quantification are publicly available on GitHub (FISH-Cellpose-ImageJ, commit 6b1d792c).

For puncta detection, each fluorescence channel was processed independently. Signal was enhanced using a Laplacian filter (FeatureJ), and puncta were detected using Fiji’s Find Maxima function with channel-specific prominence thresholds (set empirically and kept constant within each staining run). The resulting maxima mask was dilated by one pixel and puncta were counted per ROI to yield per-cell puncta counts for each target. Output tables containing image identifiers, cell indices, and per-channel puncta counts were exported as CSV files for downstream analyses.

Analyses were performed on the exported per-cell puncta tables. A cell was classified as marker-positive if its puncta count for that channel was greater than zero. This cutoff was validated on a negative-control section processed in parallel, and negative-control cells were excluded from all reported percentages. For each marker pair, cells were classified as positive for the receptor only, positive for the partner marker only, or double-positive. Percentages were calculated separately for each animal relative to all segmented cells from that animal, and the values shown are the means of the per-animal percentages. Where *oxgr1a.1*, *slc12a10.2*, *atp6v1aa*, and *trpv6* were detected in a single four-plex staining, the three pairwise comparisons derive from the same cells and share a common denominator. The quantification is descriptive; no inferential statistics were applied. Percentages were plotted in GraphPad Prism (version 10).

### Single-cell RNA-sequencing analysis

The processed Seurat object from a published adult zebrafish gill dataset (GEO: GSE198044) (*20*) was downloaded and analyzed in R using Seurat in RStudio. No re-processing or re-clustering was performed; the original authors’ cluster annotations were retained. Marker gene expression was visualized using built-in Seurat plotting functions.

### Statistical analysis

Concentration–response curves were fitted and summary statistics and plots generated in GraphPad Prism (version 10). For the inositol phosphate accumulation assay, n refers to the number of independent assay runs; measurements within each run were performed in duplicate and averaged before normalization. Potencies are reported as EC50 with the corresponding logEC50 ± SEM. Fold-changes in potency are ratios of fitted EC50 values; the pharmacological comparisons are descriptive and no inferential statistics were applied. For the ELISA, n refers to the number of independent assay runs; four technical replicates per run were averaged before normalization, and within each run 100% was defined as the mean hHCAR2 signal and 0% as the mean of the two negative controls (pCMV and no DNA). Receptors were compared with pCMV by one-way ANOVA (F(7,16) = 62.17, P < 0.0001) followed by Dunnett’s multiple comparisons test; adjusted P values are reported, with α = 0.05. RT-qPCR was performed in technical triplicate for each of three biological replicates. RNAscope puncta quantification is descriptive; no inferential statistics were applied. Unless stated otherwise, data are presented as mean ± SEM; the number of independent experiments or animals is given in each figure legend.

## Acknowledgments

We thank Nataliia Tiutcheva for help with tissue sectioning and multiplex RNAscope *in situ* hybridization, and Richard De Mets for sharing and supporting the Fiji macro pipeline used for RNAscope puncta quantification, as well as Marianne G. Johansen and Anja A. Petersen for technical support with the inositol phosphate accumulation assays. We also thank the CCB Spatial Metabolomics Expertise Center for their help with the spatial metabolomics.

## Author contributions

Conceptualization: S.H., J.T.T., P.R.L., T.W.S. Methodology: S.H., D.D., R.T., M.P., O.D. Software: S.H., D.D., R.T. Validation: S.H. Formal analysis: S.H., A.S., M.P., O.D. Investigation: S.H. Resources: R.A.M.C., E.J.V., M.S.E., M.P., J.R., E.P., P.R.L., T.W.S. Data curation: S.H. Writing – original draft: S.H. Writing – review and editing: S.H., D.D., R.T., A.S., R.A.M.C., E.J.V., M.S.E., M.P., J.R., E.P., O.D., J.T.T., P.R.L., T.W.S. Visualization: S.H. Supervision: J.T.T., P.R.L., T.W.S. Project administration: S.H., P.R.L. Funding acquisition: S.H., T.W.S.

## Data, code, and materials availability

All data and code needed to evaluate and reproduce the results in the paper are present in the paper and/or the Supplementary Materials. The Fiji macros used for RNAscope puncta quantification are available on GitHub (FISH-Cellpose-ImageJ). MALDI-MSI data are available from the corresponding author on request.

